# Surface-modified MSC-sEVs deliver therapeutic cargo to hepatocytes for Improved Liver Tropism and Therapeutic Efficacy in Liver Disease Models

**DOI:** 10.64898/2026.12.16.774110

**Authors:** Meenakshi Mendiratta, Sujata Mohanty

**Author notes:** **Address for Correspondence** Professor Sujata Mohanty Stem Cell Facility, All India Institute of Medical Sciences, New Delhi, India-110029.

## Abstract

It is worth noting that hepatocyte-targeted, cargo-engineered tiny extracellular vesicles have the ability to combat fibrosis through immunomodulatory and antioxidative mechanisms. This is because liver fibrosis is mostly caused by prolonged hepatocyte damage. This study utilizes small Extracellular Vesicles derived from mesenchymal stem cell (MSC-sEVs) to administer the therapeutic microRNA miR-125b-5p, which inhibits profibrotic signaling. The vesicles are surface-functionalized with a cationized pullulan ligand using carbonyldiimidazole (CDI) chemistry, allowing for the selective targeting of the asialoglycoprotein receptor (ASGPR), which is abundant on hepatocytes. The study also documented minimal toxicity and excellent physicochemical stability of the MSC-sEVs formulation. Efficacious functionalization of the pullulan surface and loading of miR-125b-5p were thoroughly confirmed. We assessed T-cell proliferation, Treg induction, helper T-cell polarization, and macrophage phenotypic polarization in vitro to determine the immunomodulatory effects of naïve and modified sEVs. In HEPG2 cells, the effects of hydrogen peroxide (HₖO₂) on mitochondrial function were investigated by means of the MitoSOX and JC-1 assays. The biodistribution analysis, histopathological evaluation, biochemical profiling, and quantification of fibrotic, pro-inflammatory, and anti-inflammatory markers, as well as mechanistic investigations of the TGF-β/SMAD pathways, were used to validate the in vivo therapeutic efficacy in a model of chronic liver disease induced by carbon tetrachloride (CCl₄). Our results showed that stressed hepatocytes absorbed Bi-bioengineered sEVs (sEVs^B^) more efficiently, leading to high levels of biodistribution in liver-specific cells in vitro and increased intracellular miR-125b-5p. This increased miR-125b-5p showed strong immunomodulatory effects, such as suppressing CD3⁺ T-cell proliferation, inducing regulatory T-cells, promoting helper T-cell polarization, and shifting macrophage phenotype to M2. In addition, sEVs^B^ increased mitochondrial membrane potential and decreased reactive oxygen species in mitochondria remarkably in vitro. In the same way, the in vivo CLD model showed that sEVs^B^ was more effective in enhancing liver function, decreasing inflammation, and attenuating fibrosis via inhibiting the TGF-β/SMAD2/3 signaling pathways. In conclusion, our work showcases a platform for delivering miRNA to hepatocytes via ligand-guided extracellular vesicles, which successfully reduces liver fibrosis. our platform has the makings of a precision nanomedicine strategy for chronic liver illness.

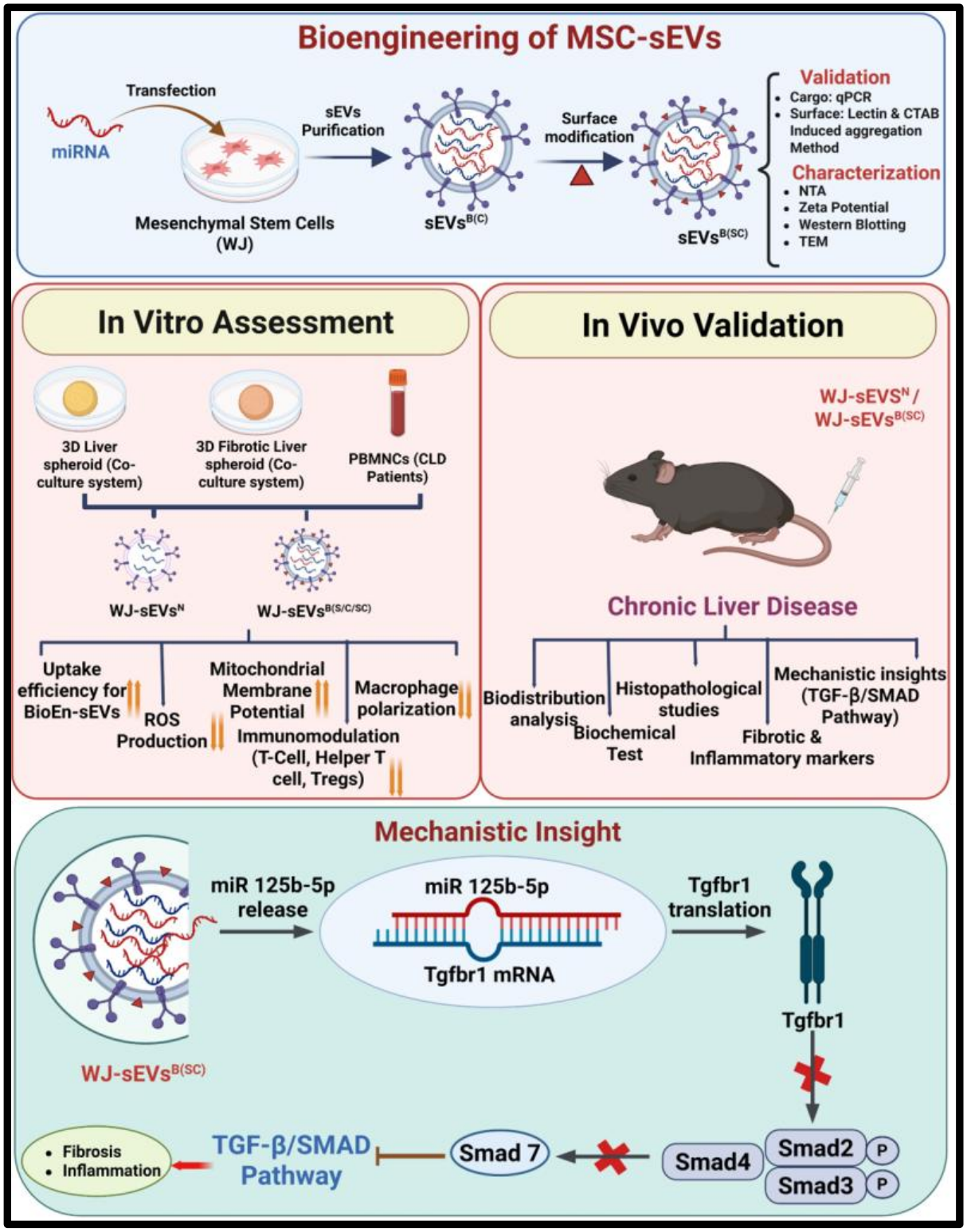

## 1. Introduction

Liver fibrosis, cirrhosis, liver failure, and hepatocellular cancer are the hallmarks of chronic liver disease (CLD), a significant cause of mortality worldwide [1,2]. Oversaturation of the liver with extracellular matrix (ECM) causes fibrosis by damaging the structure of the liver and reducing its ability to function normally [2,3]. The main drivers of fibrogenesis, according to traditional thinking, are hepatic stellate cells (HSCs), which, when injured, transform into myofibroblasts that produce collagen [2,3]. But there is mounting evidence that hepatocytes are important regulators of fibrotic progression upstream. Hepatocytes under stress or injury release inflammatory, apoptotic, and metabolic signals that create an environment that encourages fibrosis in the liver [4,5]. This, in turn, activates Hepatic Stellate Cells (HSCs), draws in immune cells, and keeps ECM deposition going. Therefore, hepatocyte-directed therapies are necessary since therapeutic approaches that just target HSCs might not be enough to stop or reverse fibrosis development [4]. MicroRNAs (miRNAs), small interfering RNAs (siRNAs), and antisense oligonucleotides are RNA-based treatments that have recently become potent tools for regulating gene expression and resolving harmful signaling pathways in long-term disorders. By restoring hepatic homeostasis and regeneration capability, RNA interference (RNAi) techniques can decrease pro-fibrotic, pro-inflammatory, and cell-death pathways all at once in the setting of liver fibrosis [9]. Despite the potential benefits, there are still major obstacles to the delivery of RNA-based medicines that prevent their clinical application. There is limited therapeutic efficiency and the possibility of off-target consequences with naked RNA molecules since they are intrinsically unstable in circulation, easily degraded by enzymes, may trigger innate immune responses, and do not possess cell-type selectivity. One promising approach to address problems is delivery systems based on nanomedicine. The endogenous origin, intrinsic biocompatibility, minimal immunogenicity, phospholipid bilayer-mediated cargo protection, and small extracellular vesicles (sEVs) have made them a highly sought-after nanocarrier among those currently on the market. To facilitate effective intercellular communication and regulation of recipient cell signaling, sEVs naturally carry a wide variety of bioactive substances, such as lipids, proteins, and regulatory RNAs [7]. Among the cell-free treatments for CLD that have shown promise are sEVs produced from mesenchymal stem cells (MSCs), which have shown strong anti-inflammatory, anti-fibrotic, and regenerative benefits in animal models of liver damage [8].

However, the inability to target specific cells or tissues is a big drawback of unmodified MSC-sEVs. The delivery of therapeutic payload to hepatocytes is diluted and the danger of off-target effects increases after systemic administration of sEVs because they undergo broad biodistribution and are taken up by many hepatic cell types, such as Kupffer cells, endothelial cells, and HSCs. Because of this nonspecific absorption, sEVs-based treatments are not as effective as they may be and therapeutic precision is compromised. An novel and game-changing approach to this problem is the bioengineering of sEVs membranes to impart cell-specific targeting. Evidence suggests that targeting ligands attached to the surface of sEVs by lipid conjugation, chemical coupling, or receptor-ligand engineering can improve biodistribution, cellular uptake, and therapeutic results. Because of its preferential expression on hepatocytes and its role in the receptor-dependent endocytosis of ligands carrying galactose or N-acetylgalactosamine (GalNAc) moieties, the asialoglycoprotein receptor (ASGPR) is an appealing target in hepatocyte-targeted treatment [6,10]. Therefore, preferential homing and absorption by hepatocytes can be achieved by conjugating carbohydrate-based ligands, such pullulan or galactose, to the sEVs membrane [11]. Engineering the cargo composition of sEVs offers an improved level of therapeutic control, going beyond surface targeting. When certain hepatoprotective miRNAs are loaded into sEVs, they may precisely modulate inflammatory, fibrotic, apoptotic, and metabolic dysfunctional pathways that affect hepatocytes [12]. To improve targeting specificity, optimize therapeutic efficacy, and decrease off-target effects, a synergistic strategy is given by dual engineering of sEVs, which combines ligand-guided surface alteration with therapeutic miRNA enrichment. Using hepatocytes, and fibroblast cells-IHF, among other non-hepatic cell types, we methodically assessed the uptake efficiency of these modified sEVs. As far as we are aware, this work is the first to show that bioengineered-sEVs significantly ameliorate liver fibrosis by improving hepatocyte-specific targeting while reducing off-target toxicity. Our technique makes it possible to precisely modulate hepatocyte-driven fibrogenic pathways without endangering cells by combining ligand-guided administration with therapeutic miRNA loading. To circumvent the drawbacks of traditional sEVs therapies for chronic liver disease (CLD), we engineered a hepatocyte-targeted sEVs platform from tissue-specific MSC. To achieve this, we used amphiphilic linkers to attach a hepatocyte-specific carbohydrate ligand to the sEVs, which enhanced their uptake through ASGPR, and we loaded them with therapeutic miRNA cargo at the same time. Our working hypothesis was that these modified sEVs would target fibrotic livers specifically, reestablish mitochondrial homeostasis, alter important signaling pathways that promote fibrosis and inflammation, and concentrate mostly in hepatocytes. Our goals in implementing this technique were to reduce harm to hepatocytes, interfere with factors that trigger fibrogenesis from the outside, and encourage the liver to heal itself.

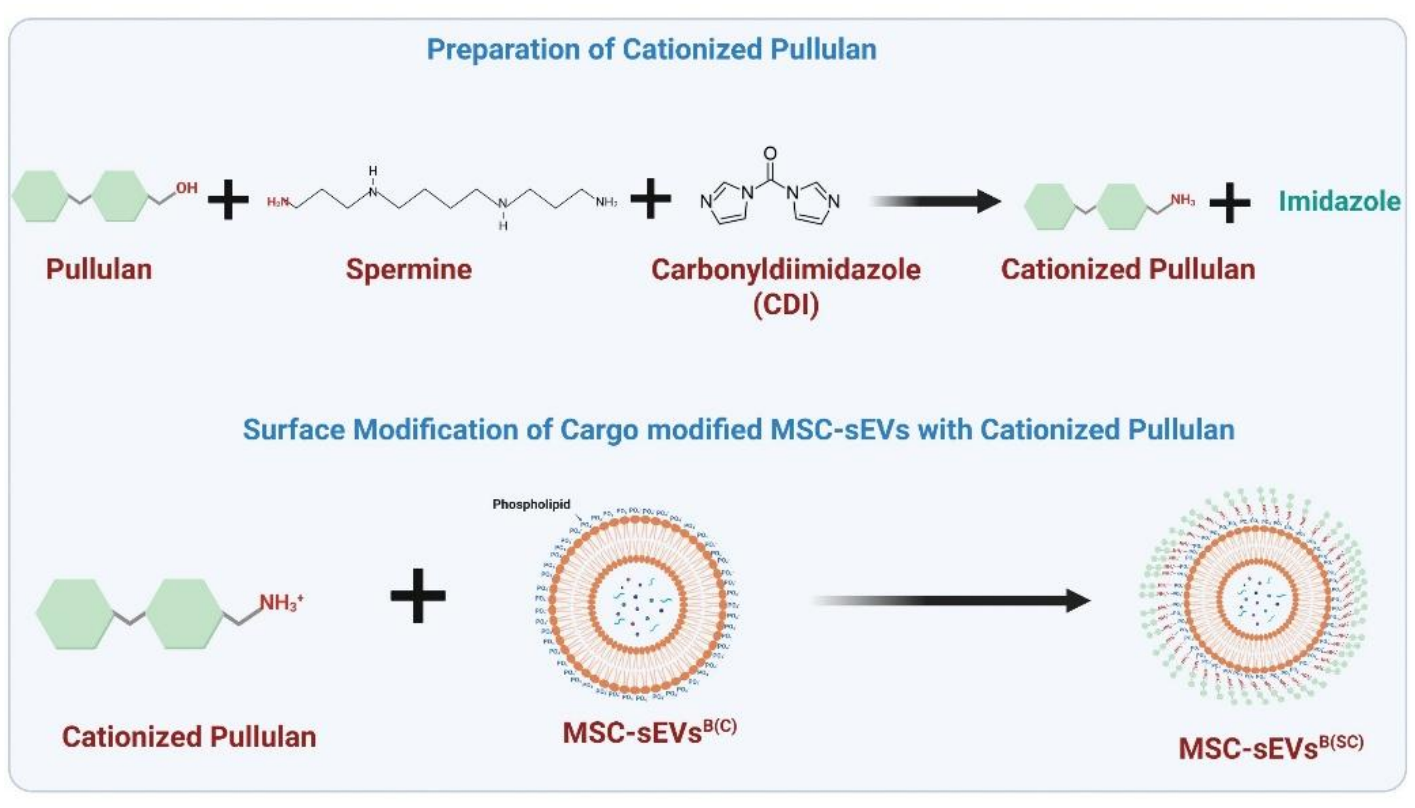

## 2. Results

### 2.1 Characterization of Tissue Specific MSC

MSC isolated from BM and WJ exhibited all characteristic features as per International Society of Cell and Gene Therapy (ISCT) guidelines including plastic adherence, fibroblast-like spindle morphology, trilineage differentiation, presence of surface markers CD29, CD90, CD73, CD105, HLA I, and the absence of CD34, CD45, and HLA II **(Figure S1).** These observations confirm that the isolated cell populations meet the established criteria for bona fide MSC and are suitable sources for EVs production. The comparable phenotypic characteristics between BM- and WJ-derived MSC also suggest that any downstream functional differences observed in their derived sEVs are likely attributable to intrinsic tissue-specific biological properties rather than variations in MSC identity.

**Figure S1:**
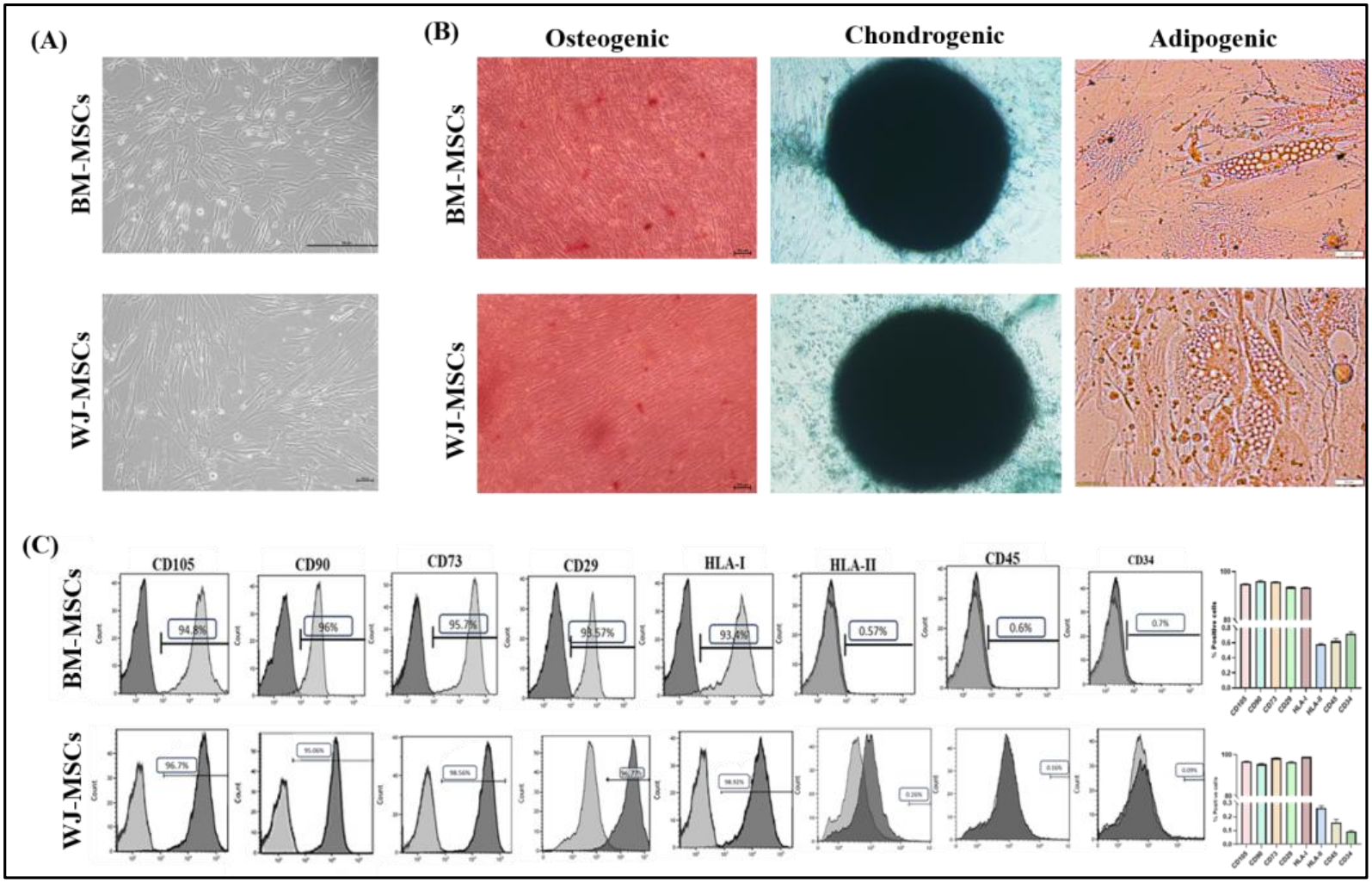
(A) Representative images of Bone Marrow and Wharton’s Jelly MSCs showed fibroblast-like morphology (Scale bar: 100µm). (B) Trilineage staining of MSCs: Alizarin Red staining for osteocyte differentiation; Alcian blue staining for chondrocyte differentiation; and Oil red o staining for Adipocyte differentiation (Scale bar: 100µm). (C) Flow cytometric analysis of MSCs for positive surface markers CD90, CD105, CD29, CD73 and HLA-I and negative surface markers HLA-II and CD34/45

### 2.2 Characterization of sEVs modified with cationized pullulan and miRNA

The successful surface modification of sEVs with cationized pullulan was confirmed using lectin-mediated aggregation assays. **Figure 1B** shows the change of solution turbidity. The turbidity of solution containing tissue specific MSC derived sEVs^B(S)^ and sEVs^B(SC)^ increased with time after the addition of RCA120, but the solution returned to a transparent state after the addition of D-galactose. That indicated the aggregation of sEVs modified with cationized pullulan by the addition of RCA120. BM- and WJ-derived sEVs^B^ (S-sEVs & SC-sEVs) showed the maximum interaction with lectin compared to sEVs^N^ (BM/WJ) shown in **Figure 1B**. This reversible aggregation suggests that the sEVs^B^ possess functional surface ligands capable of receptor-mediated interactions, which is critical for hepatocyte targeting.

**Figure 1:**
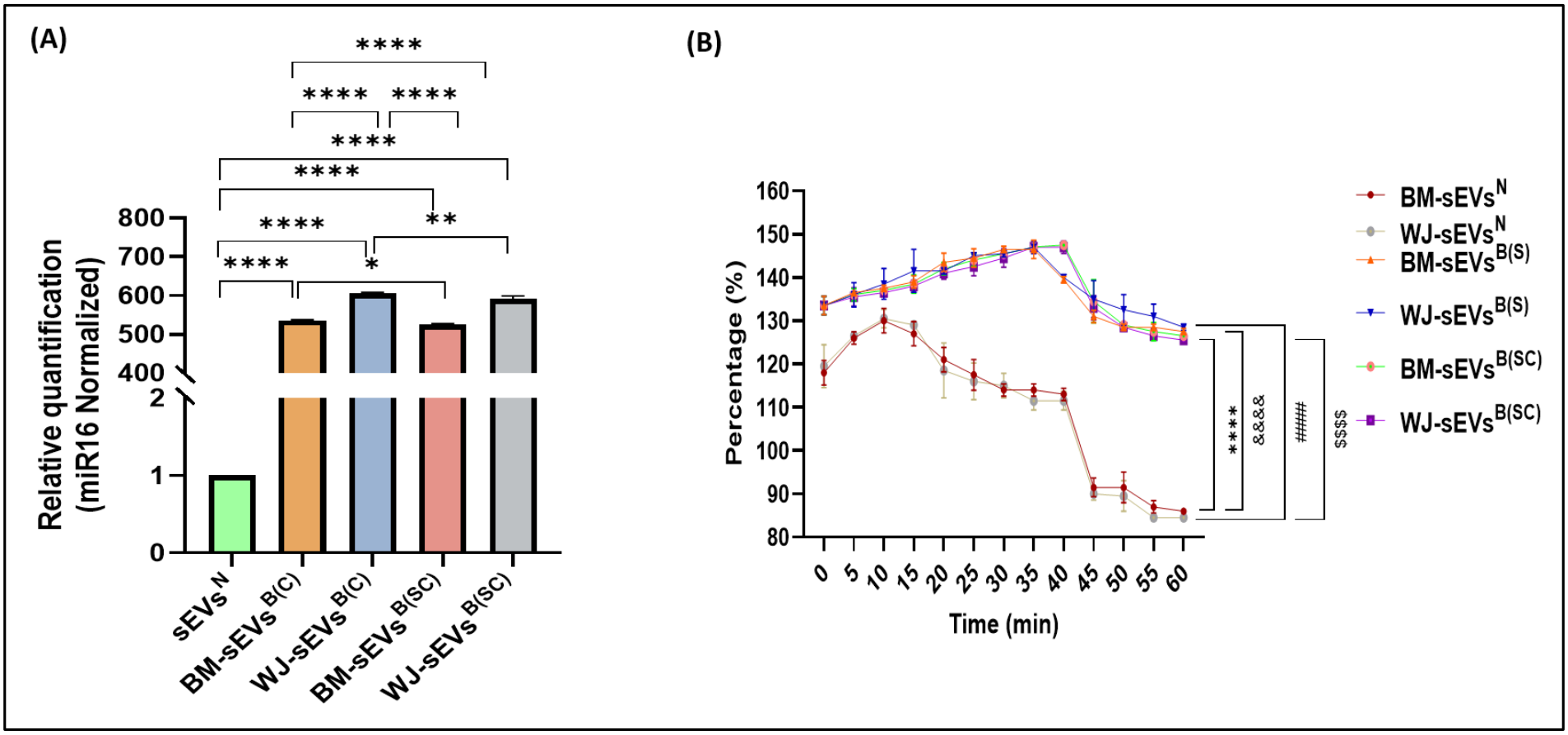
Validation of hepatoprotective miRNA cargo and cationized pullulan surface modification in sEVs. (A) Quantitative analysis showing upregulated expression of hepatoprotective miRNA in sEVs^B(C/SC)^ (B) Light absorbance measurement after RCA120 addition confirms the presence of cationized pullulan on the surface of modified sEVs^B^ ^(S/SC)^. Abbreviation-N: Naïve; B: Bi-Bioengineered, C: Cargo, S: Surface, SC: Surface-Cargo. Data are shown as mean ± SD; Statistical analysis: &&&& p < 0.0001 (BM-sEVs^N^ Vs BM-sEVs^B(S)^), ****p < 0.0001 (BM-sEVs^N^ Vs BM-sEVs^B(SC)^), #### p < 0.0001 (WJ-sEVs^N^ Vs WJ-sEVs^B(S)^), $$$$ p < 0.0001 (WJ-sEVs^N^ Vs WJ-sEVs^B(S)^). All experiments were done in triplicates

Furthermore, quantitative analysis revealed a substantial enrichment of hepatoprotective miRNA within sEVs^B^. Figure 1a shows the enhancement of hepatoprotective miRNA in BM-sEVs^B(C)^ (∼510 Fold) and BM-sEVs^B(SC)^ (∼500 Fold) and WJ-sEVs^B(C)^ (∼600 Fold) and WJ-sEVs^B(SC)^ (∼580 Fold) **Figure 1A**. These results demonstrate the high loading efficiency achieved through the bioengineering strategy, suggesting enhanced therapeutic payload delivery.

Tissue-specific MSC derived sEVs^N^ and sEVs^B^ (BM/WJ) were characterized as per MISEVS guidelines. Nanoparticle Tracking Analysis of BM-sEVs^N^, WJ-sEVs^N^, BM-sEVs^B^ and WJ-sEVs^B^ showed bell-shaped particle size peaking at mode 52nm ± 2nm, 46nm ±1nm, 189nm ± 2nm and 198 ± 1nm respectively **(Figure 2A(i))**. Although surface engineering increased sEVs size, the particles remained within the <200 nm range characteristic of small EVs. The particle concentration of BM-sEVs^N^, WJ-sEVs^N^, BM-sEVs^B^ and WJ-sEVs^B^ was 3.8 x10^7^, 4.5 x10^7^, 3.7 x10^7^, and 4.5 x10^7^ **(Figure 2A(ii)).** Particle concentrations remained comparable across groups (Figure 2A(ii)), indicating that engineering did not significantly affect sEVs yield.

**Figure 2:**
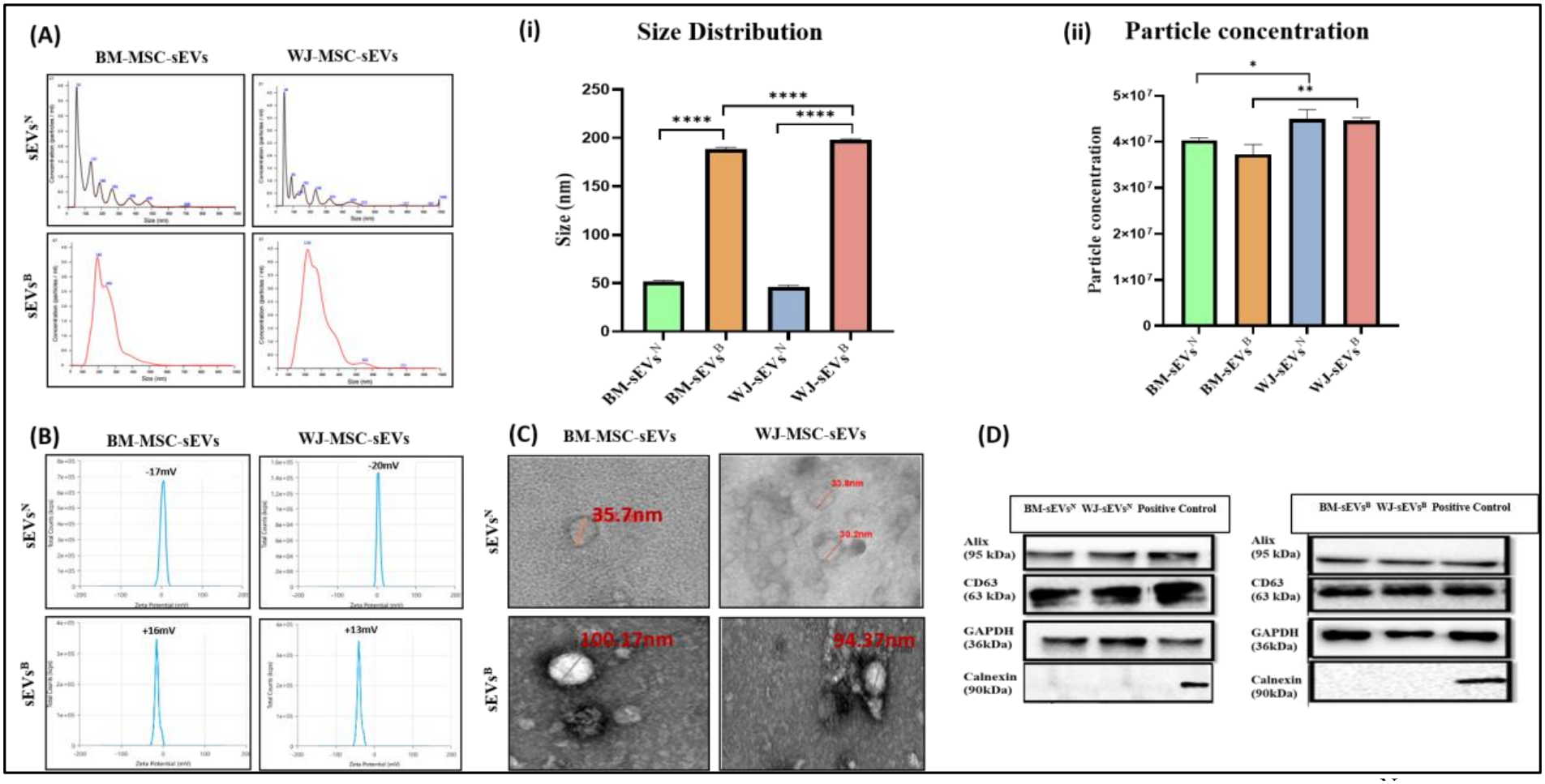
Characterization of tissue-specific (BM/WJ) human MSC-derived sEVs^N^ and sEVs^B^ for (A) Size distribution (i) & Particle concentration (ii) analysis using Nanoparticle Tracking Analysis (NTA) (B) Surface charge distribution using Zeta Sizer (C) Morphological analysis by Transmission Electron microscopy (TEM) (Scale Bar =200nm) (D) Western blot shows the presence of Alix, CD63, GAPDH, & absence of calnexin. Abbreviation-N: Naïve; B: Bi-Bioengineered. Data are shown as mean ± SD; Statistical analysis: ****p < 0.0001, **p < 0.01, *p < 0.05. All experiments were done in triplicates.

Zeta potential analysis further confirmed successful surface modification. BM-sEVs^N^ and WJ-sEVs^N^ exhibited negative surface charges of -17mV and -20mV whereas BM-sEVs^B^ and WJ-sEVs^B^ became positive charge after the modification of the surface of BM-sEVs^N^ and WJ-sEVs^N^ with cationized pullulan of +16mV and +13 mV **(Figure 2B)**. This shift in surface charge may enhance cellular interaction and uptake through electrostatic attraction with negatively charged cellular membranes. Along with Zeta potential, we observed cup-shaped morphology with intact membrane integrity of both tissue specific MSC derived sEVs^N^ and sEVs^B^ using Transmission electron microscopy **(Figure 2C).** Western blot results revealed that both tissue specific MSC derived sEVs^N^ and sEVs^B^ express sEVs surface protein CD63, cytoplasmic proteins ALIX, and the absence of sEVs-negative marker Calnexin **(Figure 2D),** confirming the purity of the isolated sEVs.

### 2.3 Superior Targeting Ability of sEVs^B^ towards stressed hepatocytes

To evaluate whether surface engineering enhanced hepatocyte targeting, the internalization of PKH-labeled sEVs was analyzed in HepG2 cells. Fluorescence microscopy revealed significantly higher number of PKH spots in the cells as red spots when treated with BM-sEVs^B^ (p< 0.0001) & WJ-sEVs^B^ (p< 0.0001) compared to BM-sEVs^N^ & WJ-sEVs^N^ **(Figure 3A).** Cellular accumulation of PKH was observed as red fluorescent spots at 6h, which were located around the DAPI-stained nucleus in the group treated with PKH-labeled sEVs^B^, and sEVs^N^, suggesting efficient intracellular uptake. Quantitative image analysis further demonstrated a significantly increased number of PKH spots (p< 0.0001) was observed in the group treated with sEVs^B^, whereas the sEVs^N^ were not internalized into HepG2 cells to the same (p< 0.001) as the sEVs^B^.

**Figure 3:**
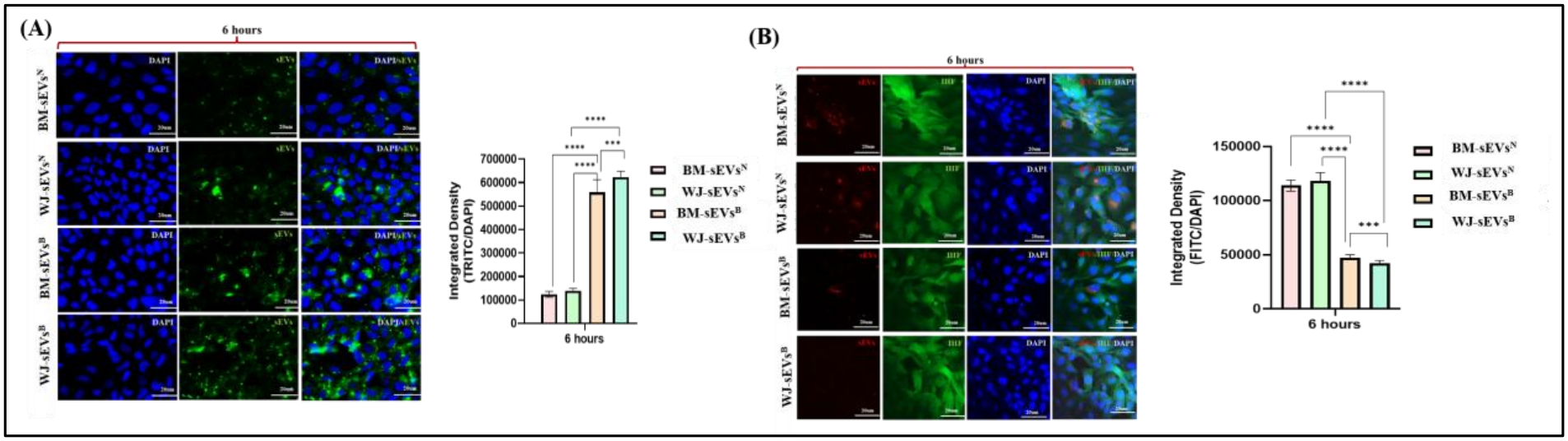
Uptake efficiency of sEVs^B^. Enhanced internalization of sEVs^B^ by (A) HEPG2 compared to (B) IHF at 6hr. Abbreviation-N: Naïve; B: Bi-Bioengineered. Data are shown as mean ± SD; Statistical analysis: ****p < 0.0001. All experiments were done in triplicates.

To investigate the enhanced targeting ability of sEVs^B^, Non-Hepatic Cell (IHF) were co-cultured with sEVs^B^ and sEVs^N^. Fluorescent microscopy analysis observed low levels of PkH signal in sEVs^B^ (p< 0.001) treated non-hepatic cells (p< 0.0001) at 6h (**Figure 3B)**. These findings indicate that cationized pullulan-mediated surface modification enhances the interaction between sEVs^B^ and hepatocytes, likely through carbohydrate-recognition receptors expressed on hepatic cells.

### 2.4 Efficient Mitochondrial ROS & membrane potential alleviation by sEVs^B^ as compared to their Naïve Counterparts

Mitochondrial dysfunction plays a critical role in hepatocellular injury and fibrosis progression. The comparative efficacy of sEVs in alleviating mitochondrial dysfunction in IHF and HEPG2 was assessed via mitoSOX assay to measure the mitochondrial superoxide levels, and JC-1 dye staining to assess the mitochondrial membrane potential (MMP). The mitoSOX assay revealed that all sEVs-treated groups significantly reduced mitochondrial superoxide in IHF and HEPG2, measured both by the percentage of affected cells. The ROS% of HEPG2 Cells was significantly lower in the sEVs^B(SC)^-treated group, compared to each other with their respective Tissue specific treated group in the order: WJ-sEVs^B(SC)^ (p< 0.0001) > WJ-sEVs^B(C)^ (p< 0.001) > WJ-sEVs^B(S)^ (p< 0.01) > WJ-sEVs^N^ > BM-sEVs^B(SC)^ (p< 0.0001) > BM-sEVs^B(C)^ (p< 0.001) > BM-sEVs^B(S)^ (p< 0.01) > BM-sEVs^N^ (**Figure 4A (i)**). In HEPG2 cells, the effect on superoxide reduction was even more pronounced, as all sEVs-treated groups significantly lowered superoxide levels compared to the untreated control (p < 0.0001) (**Figure 4A (i)**). In contrast, IHF cells did not exhibit a significant reduction in ROS levels following treatment with tissue specific sEVs^B^ (**Figure 4A (ii)**). These findings suggest that bioengineering strategies enhance the intrinsic cytoprotective properties of MSC-sEVs. Similar antioxidant effects of MSC-derived EVs have been reported in previous studies, where EV-mediated transfer of regulatory miRNAs and antioxidant enzymes was shown to attenuate mitochondrial ROS production and cellular oxidative stress in injured hepatocytes.

**Figure 4:**
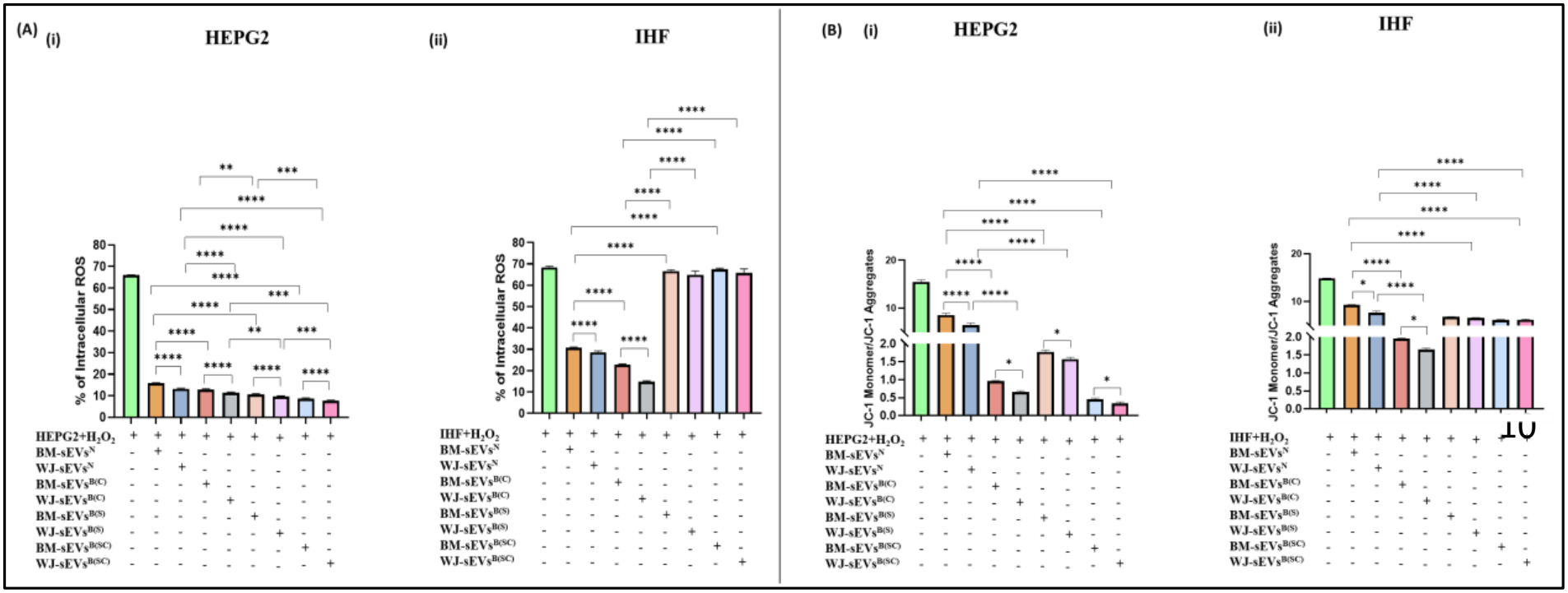
Regulation of Intracellular ROS level & mitochondrial membrane potential in HEPG2 & IHF cells after sEVs^B(S/C/SC)^ treatment. (A) Quantitation of intracellular ROS levels in (i) HEPG2 & (ii) IHF cells after the treatment of tissue-specific (BM/WJ) human MSC-derived sEVs^N^ and sEVs^B(C/S/SC)^ by Flow cytometry. (B) JC-1 assay for quantification of mitochondrial membrane permeability expressed as JC-1 monomer/J-aggregates ratio in (i) HEPG2 & (ii) IHF cells after the treatment of tissue-specific (BM/WJ) human MSC-derived sEVs^N^ and sEVs^B(C/S/SC)^ by Flow cytometry. Abbreviation-N: Naïve; B: Bi-Bioengineered, C: Cargo, S: Surface, SC: Surface-Cargo. Data are shown as mean ± SD; Statistical analysis: ****p < 0.0001, ***p < 0.001, **p < 0.01, *p < 0.05. All experiments were done in triplicates

Additionally, MMP recovery was assessed in both cell types using JC-1 dye staining. “JC-1 staining further demonstrated that sEVs^B^ significantly restored mitochondrial membrane potential in both hepatic and non-hepatic cells. Notably, All sEVs-treated groups significantly improved MMP in HEPG2 cells compared to the untreated control (p< 0.0001), with WJ-sEVs^B(SC)^ achieving the highest restoration of JC-1 monomers/J-aggregates ratio, performing better than all other groups in the order: WJ-sEVs^B(SC)^ (p< 0.0001) > WJ-sEVs^B(C)^ (p< 0.001) > WJ-sEVs^B(S)^ (p< 0.01) > WJ-sEVs^N^ > BM-sEVs^B(SC)^ (p< 0.0001) > BM-sEVs^B(C)^ (p< 0.001) > BM-sEVs^B(S)^ (p< 0.01) > BM-sEVs^N^ (**Figure 4B (i)**). Notably, WJ-sEVs^B(SC)^ achieved the highest restoration of the JC-1 aggregates-to-monomers ratio, indicating improved mitochondrial integrity and function, thereby MMP Restoration (BM: p< 0.01, WJ: p< 0.001) (**Figure 4B (i)**). This observation is consistent with earlier reports demonstrating that MSC-derived EVs can improve mitochondrial homeostasis by regulating oxidative stress pathways, enhancing mitochondrial biogenesis, and preventing mitochondrial depolarization in damaged tissues.

In IHF cells, sEVs^B(SC)^ & sEVs^B(S)^ significantly less boosted MMP compared to other groups (p< 0.0001), effectively restoring the JC-1 aggregates-to-monomers ratio, even surpassing baseline levels (p< 0.0001) (Fig. S3 F). A tissue-specific effect was observed in both Hepatic and Non-Hepatic cells, with WJ-sEVs^B(C)^ > BM-sEVs^B(C)^ (p< 0.0001)> WJ-sEVs^B(SC)^ > BM-sEVs^B(SC)^ (p< 0.05)> WJ-sEVs^B(S)^ > BM-sEVs^B(S)^ (p< 0.05) respectively (**Figure 4B (ii)**).

### 2.5 sEVs^B^ are highly instrumental in driving macrophage polarization towards anti-inflammatory phenotype

To validate their immunomodulatory functionality, LPS-activated THP1-induced macrophages were co-cultured with tissue-specific sEVs^N^ & sEVs^B^. Herein, we observed a significant polarization of M1 macrophages towards the M2 phenotype after sEVs^B^ treatment compared to the sEVs^N^ treatment in both tissue sources. The polarization was assessed in terms of a significant increase in Arginase & CD206 expression (M2 markers; p: ≤0.0001), and the concurrent decrease in iNOS (M1 marker; p: ≤0.0001) (**Figure 5A**). These findings suggest that bioengineering of sEVs enhances their intrinsic immunomodulatory properties, thereby facilitating macrophage reprogramming toward a pro-regenerative phenotype.

**Figure 5:**
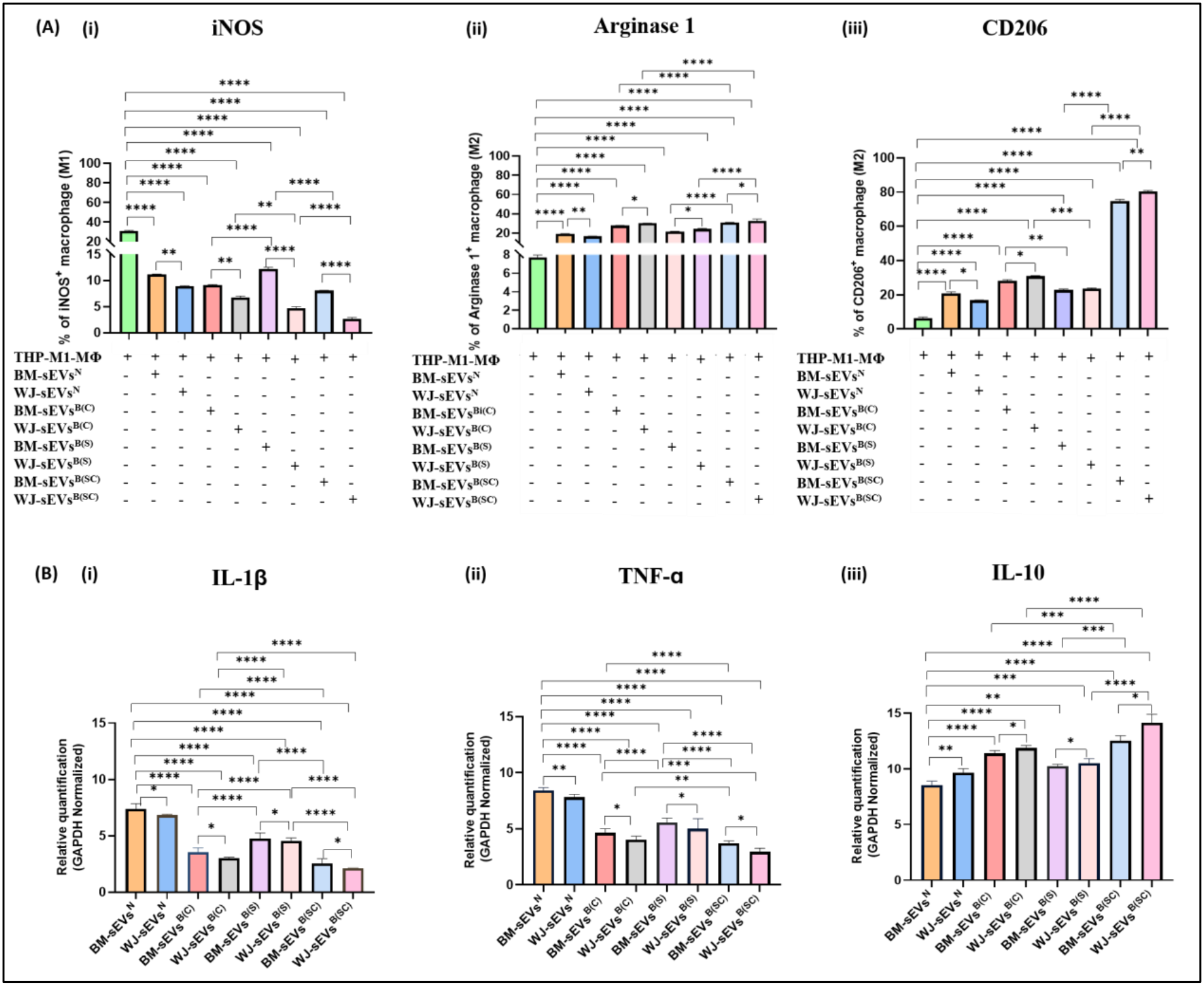
sEVs^B (SC)^ promoted macrophage repolarization. (A) Bar graph showing the expression of (i) iNOS (M1), (ii) Arginase, and (iii) CD206 (M2) after the treatment of tissue-specific (BM/WJ) human MSC-derived sEVs^N^ and sEVs^B(C/S/SC)^. (B) Relative mRNA expression of (i) IL-Iβ, (ii) TNF-α, and (iii) IL-10 after the treatment of tissue-specific (BM/WJ) human MSC-derived sEVs^N^ and sEVs^B (C/S/SC)^ by qPCR. Abbreviation-N: Naïve; B: Bi-Bioengineered, C: Cargo, S: Surface, SC: Surface-Cargo. Data are shown as mean ± SD; Statistical analysis: ****p < 0.0001, ***p < 0.001, **p < 0.01, *p < 0.05. All experiments were done in triplicates

In terms of the tissue source, it was observed that sEVs derived from WJ-MSC^B^ were more efficient in macrophage polarization as compared to the BM-MSC^B^. This was ascertained by the significant increase in anti-inflammatory M2 markers Arginase (59.68%; p:≤0.0001 and 64.51%; p:≤0.0001 in BM-sEVs^B^& WJ-sEVs^B^ respectively) & CD206 expression (24.43%; p:≤0.0001 and 53.20%; p:≤0.0001 in BM-sEVs^B^ & WJ-sEVs^B^ respectively) (**Figure 5A**). The superior polarization capacity of WJ-derived sEVs may be attributed to the intrinsic regenerative and immunomodulatory characteristics of Wharton’s jelly MSC, which are known to secrete higher levels of anti-inflammatory mediators and regulatory miRNAs.

Consistent with these phenotypic changes, cytokine gene expression analysis further supported the anti-inflammatory effects of sEVs^B^. A similar trend was also observed in the gene expression level of pro-inflammatory (IL-1β & TNFα) & anti-inflammatory (IL-10) cytokines, wherein the latter was significantly decreased, and the later was significantly increased in sEVs^B^ as compared to sEVs^N^ (p: ≤0.001) (**Figure 5B**). Collectively, these findings indicate that sEVs^B^ effectively modulate macrophage phenotype and cytokine secretion profiles, thereby promoting an anti-inflammatory microenvironment that may contribute to tissue repair and fibrosis resolution.

### 2.6 sEVs^B^ Suppress T-Cell Proliferation and Enhance Tregs Induction as one of their Immunomodulatory Mechanisms

For the evaluation of the immunomodulatory potential of sEVs^B^, we investigated their role on the proliferation of immune-inductive T cells as they are key mediators of adaptive immune responses and play a crucial role in orchestrating inflammation and immune regulation. Additionally, we assessed whether sEVs^B^ could induce a more effective polarization of T cells towards regulatory T cells (Tregs) compared to sEVs^N^.

Our results demonstrated that sEVs^B^ significantly reduced CD3^+^ T cell proliferation & enhanced their induction into Tregs as compared to sEVs^N^ in both the tissue sources (p: ≤0.0001) (**Figure 6A & 6B**). This finding is consistent with previous studies reporting that MSC-derived sEVs exert immunosuppressive effects by inhibiting T-cell activation and proliferation while promoting immune tolerance through Treg induction. Such effects have been attributed to the transfer of immunoregulatory miRNAs, cytokines, and bioactive proteins contained within MSC-derived sEVs.

**Figure 6:**
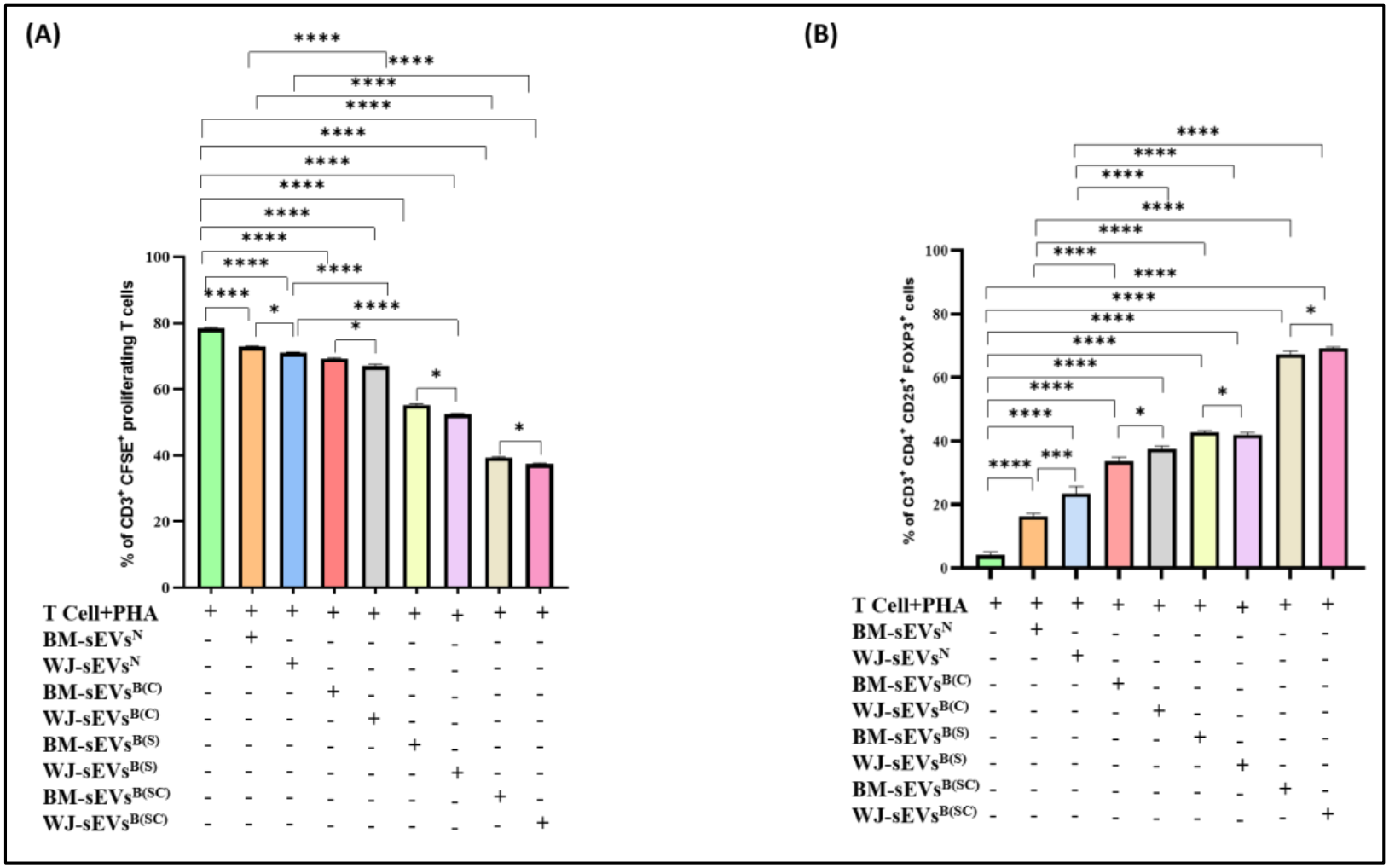
sEVS^B (SC)^ mediated suppression of T cell proliferation and induction of regulatory T cells. (A) Immunosuppressive effect of tissue-specific (BM/WJ) human MSC-derived sEVs^N^ and sEVs^B(C/S/SC)^ on the proliferation of T cells using CFSE-based T cell proliferation assay. (B) Induction of FoxP3+ Regulatory T cells after treatment with tissue-specific (BM/WJ) human MSC-derived sEVs^N^ and sEVs^B (SC)^. Abbreviation-N: Naïve; B: Bi-Bioengineered, C: Cargo, S: Surface, SC: Surface-Cargo. Data are shown as mean ± SD; Statistical analysis: ****p < 0.0001, ***p < 0.001, **p < 0.01, *p < 0.05. All experiments were done in triplicates

Notably, a tissue-specific difference was observed in the magnitude of the immunomodulatory response. WJ-sEVs^B^ were able to confer a greater reduction in T-cell proliferation as compared to the BM-sEVs^B^ (63% & 68.59%; p: ≤0.0001 respectively) **(Figure 6A).** Moreover, Treg induction was significantly enhanced in WJ-sEVs^B^ (22.12%) as compared to BM-sEVs^B^ (17.10%) **(Figure 6B).** These findings align with previous reports suggesting that Wharton’s jelly-derived MSC possess enhanced immunoregulatory capabilities relative to adult tissue-derived MSC, likely due to their primitive phenotype and enriched secretion of anti-inflammatory mediators.

sEVs^B(SC)^ also promoted Th2 polarization, as reflected by a reduced Th1/Th2 ratio, with WJ-sEVs^B(SC)^ exerting a stronger effect than BM-sEVs^B(SC)^ (p ≤ 0.01) **(Figure 7A).** Also, WJ-sEVs^B(SC)^ significantly decreased the Th1/Th17 ratio compared to BM-sEVs^B(SC)^ (p ≤ 0.0001) **(Figure 7B)**. Furthermore, Bi-bioengineered sEVs (sEVs^B(SC)^) enhance the suppression of Helper T-cell (Th1, Th17) while promoting Th2 phenotype, thereby mitigating inflammation.

**Figure 7:**
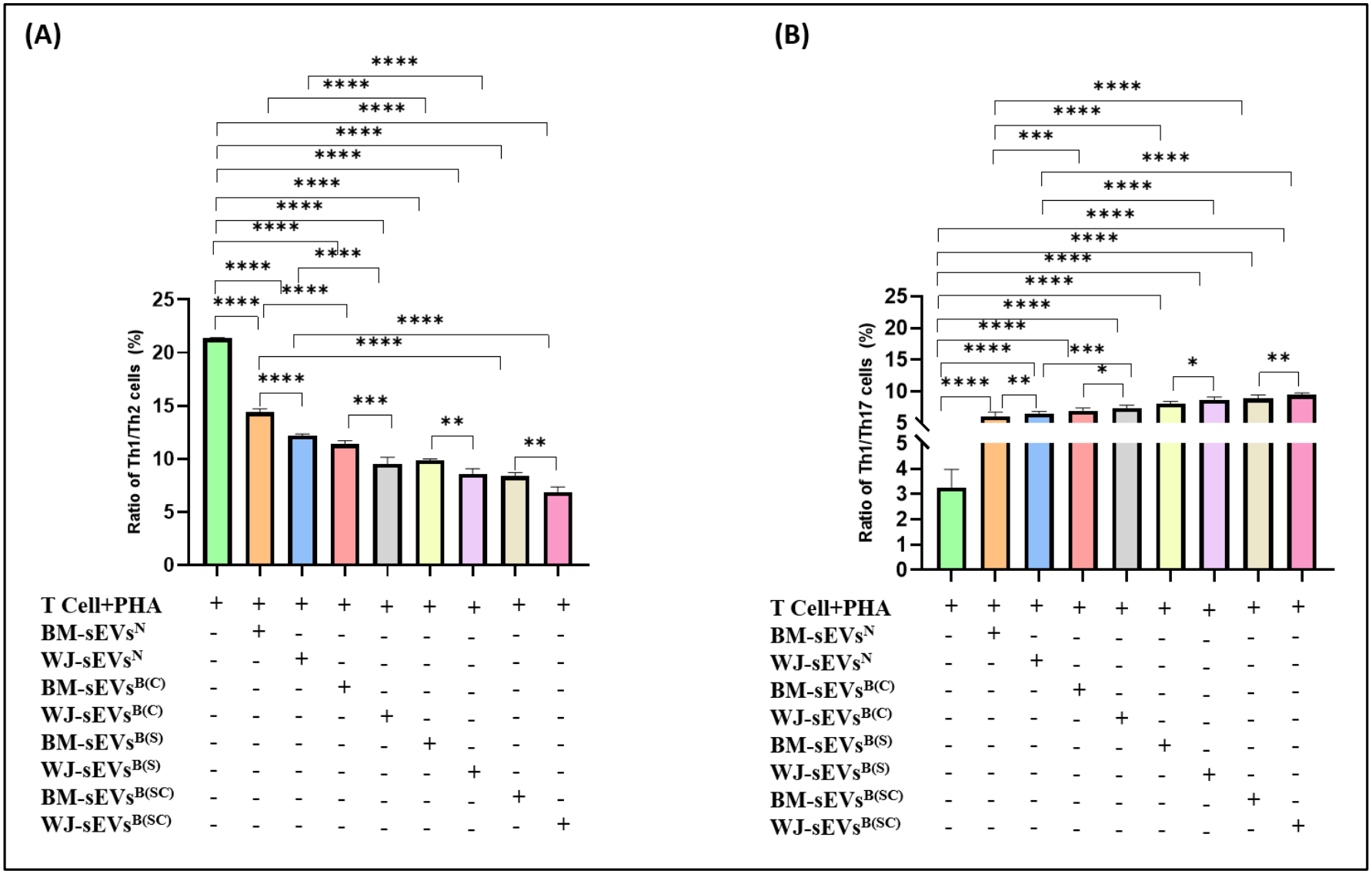
sEVs^B (S/C/SC)^ mediated polarization of helper T cells from pro-inflammatory (Th1, Th17) to anti-inflammatory (Th2) phenotype. The bar graph represents (A) the ratio of Th1/Th2 (C) Th1/Th17 ratio in the direct co-culture of tissue-specific (BM/WJ) human MSC-derived sEVs^N^ and sEVs^B (S/C/SC)^ and T-cells Abbreviation-N: Naïve; B: Bi-Bioengineered, C: Cargo, S: Surface, SC: Surface-Cargo. Data are shown as mean ± SD; Statistical analysis: ****p < 0.0001, ***p < 0.001, **p < 0.01, *p < 0.05. All experiments were done in triplicates.

### 2.7 Biodistribution Profile of Transplanted sEVs^B(SC)^ in Mice Liver

The *in vivo* targeting efficiency of sEVs^B(SC)^ was evaluated using near-infrared DiR labeling followed by IVIS imaging. After intravenous administration, biodistribution analysis revealed that sEVs^N^ were distributed across multiple organs, including the liver, lungs, and spleen. This distribution pattern is consistent with previously reported pharmacokinetics of MSC-derived sEVs^B(SC)^, which often accumulate in reticuloendothelial organs such as the liver and spleen following systemic delivery due to rapid uptake by resident macrophages and endothelial cells.

To evaluate ex-vivo targeting sEVs trafficking upon delivery, biodistribution analysis was performed. Xenolight DIR (Perkin Elmer, USA) that has emission and excitation spectra in the near infrared range (NIR) was selected for labelling 150 μg of sEVs. Unlike other lipophilic dyes, DiR has a long-lasting half-life of approx. 4 weeks and low absorption property by biological materials. Furthermore, the dose of sEVs used in this study was derived from previously published research that were specific to liver disorders. Additionally, we used a lower dose in order to determine the targeting ability of WJ-sEVs^B(SC)^ and to avoid sEVs clearance by the spleen and sequestration in other organs. Although there have been sEVseral studies in which a lower dose has been employed, the route of administration and disease have been different in this research.

After administration of sEVs through tail vein, the mice were sacrificed to observe the biodistribution of sEVs in the organs (ex-vivo imaging) such as lung, liver, spleen, kidney and heart using IVIS (Perkin Elmer, USA). After 24 h of transplantation, the biodistribution profile of WJ-sEVs^N^ & WJ-sEVs^B(SC)^in fibrotic mice revealed that WJ-sEVs^N^ were primarily entrapped in the liver, followed by the lungs and spleen, and that WJ-sEVs^B(SC)^were more specifically localized to the liver (p< 0.001) followed by spleen **(Figure 8B (i-ii)).**

**Figure 8:**
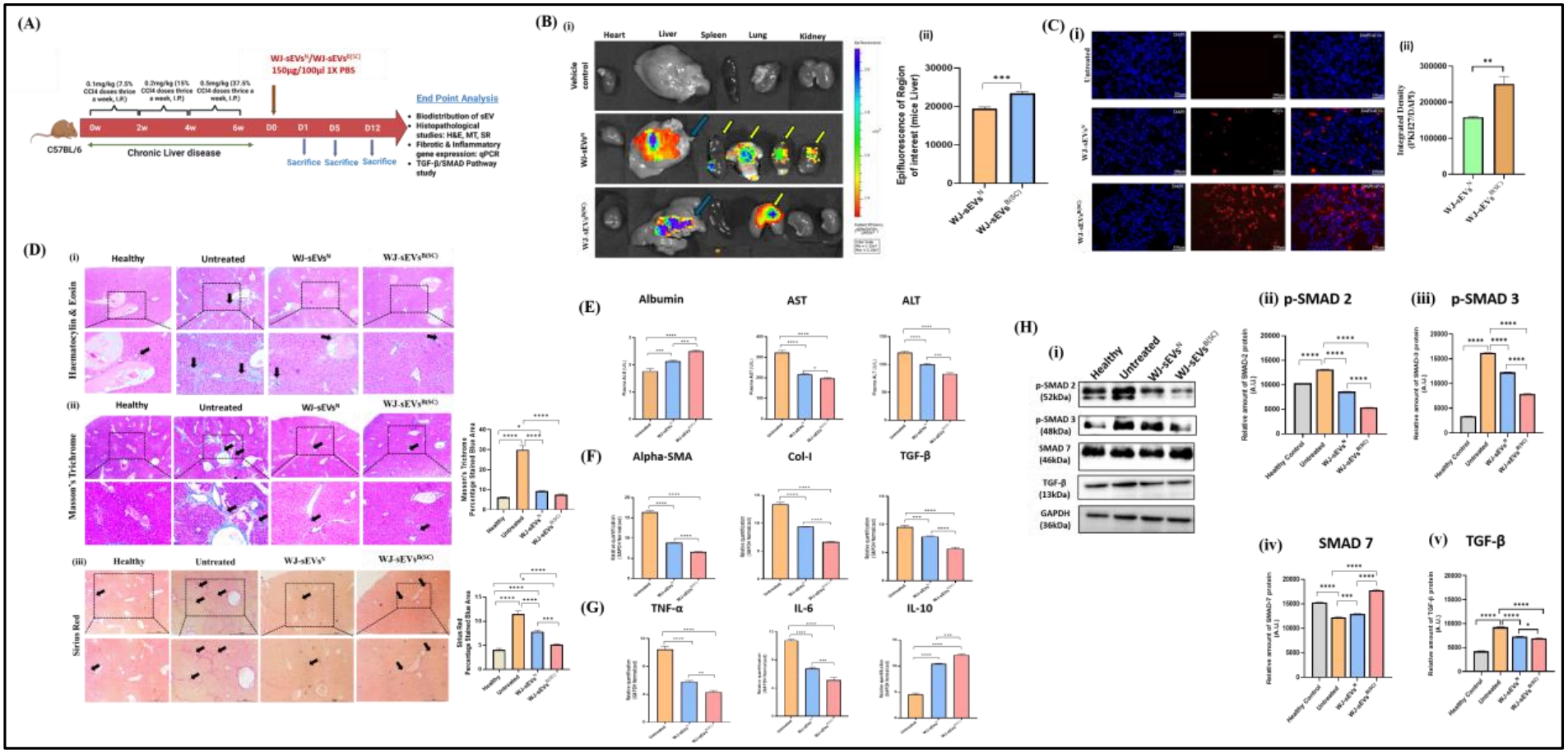
Intravenous infusion of sEVs^B(SC)^ ameliorates CCl4-induced liver fibrosis at Day 12 (A) Timeline representing WJ-sEVs^N^ and WJ-sEVs^B(SC)^ treatment in mice and sacrifice for downstream analysis (B) Biodistribution of WJ-sEVs^N^ and WJ-sEVs^B(SC)^ in Heart, Liver, Spleen, Lung & Kidney of CLD mice. (C) sEV Localization in liver tissue. Internationalization of DiR labelled WJ-sEVs^N^ and WJ-sEVs^B(SC)^ was evaluated in the liver tissues (10X). (D) Histopathological analysis of mice liver sections by (i) H&E staining (black arrows: inflammation); (ii) Masson’s Trichrome staining (black arrows: collagen deposition); and Quantitative analysis of collagen content positive area in MT staining. (iii) Sirius Red Staining (black arrows: Collagen fibers); and Quantitative analysis of collagen content positive area in SR staining. (E)The plasma levels of Albumin, ALT and AST after the treatment of WJ-sEVs^N^ and WJ-sEVs^B(SC)^. (F) Relative qPCR analysis for fibrotic genes (Col-I, TGF-β, α-SMA), (G) pro-inflammatory gene (TNF-α, IL-6), and anti-inflammatory gene (IL-10) expression after the treatment of WJ-sEVs^N^ and WJ-sEVs^B(SC)^ (H) WJ-sEVs^B(SC)^ regulates the TGF-β/Smad2/Smad3/Smad7 signaling pathway. (i) The protein expression levels of Smad2, Smad3, Smad7 and TGF-β in the liver tissues after the treatment of WJ-sEVs^N^ and WJ-sEVs^B(SC)^ were determined by western blot analysis. The relative protein expression of (ii) p-Smad2, (iii) p-Smad3, (iv) Smad7 and (v) TGF-β. Abbreviation-N: Naïve; B: Bi-Bioengineered, SC: Surface-Cargo. Data are shown as mean ± SD; Statistical analysis: ****p < 0.0001, ***p < 0.001, **p < 0.01, *p < 0.05. All experiments were done in triplicates.

### 2.8 Localization of WJ-sEVs^B(SC)^in Liver Tissue in CLD Mouse Model

Immunofluorescence analysis was performed on liver tissue collected on day 12 from CLD mouse model to evaluate the localization of WJ-sEVs^B(SC)^. DAPI staining (blue) was used to visualize nuclei, while the red fluorescence signal represented the labeled sEVs. In both models, the merged images demonstrated detectable red fluorescence in liver tissue around the nuclei following WJ-sEVs^B(SC)^& WJ-sEVs^N^ administration, indicating the localization of the administered sEVs within the hepatic tissue. The fluorescence signal was significantly higher in WJ-sEVs^B(SC)^in CLD (*p* < 0.0001) mouse model compared to WJ-sEVs^N^, suggesting enhanced delivery and localization of WJ-sEVs^B(SC)^in hepatic tissue of CLD mice model at D12 **(Figure 8C (i-ii))**.

### 2.9 MSC-sEVs^B(SC)^ Alleviates CCl4-Induced Liver Fibrosis in mice model

Carbon tetrachloride (CCl4) is extensively employed as a hepatotoxic agent in liver fibrosis models due to its ability to replicate the pathophysiological features of human fibrosis. In this study, a CCl4-induced murine model was utilized to evaluate the therapeutic effects of WJ-sEVs^N^ and WJ-sEVs^B(SC)^on fibrosis. Blood biochemistry analyses revealed a significant reduction in ALT (p< 0.0001) and AST (p< 0.0001) levels, accompanied by a significant increase in plasma albumin levels (p< 0.0001) in the WJ-sEVs^B(SC)^-treated group compared with the untreated group. Similar trends were observed in the WJ-sEVs^N^ group, with significant changes in ALT, AST, and albumin levels (*p* < 0.001) compared with the untreated group **(Figure 8E (i-ii))**.

Histopathological examination of liver sections demonstrated a marked reduction in portal and lobular inflammation post WJ-sEVs^B(SC)^ treatment **(Figure 8D (i))**, along with decreased collagen bridging and deposition, as evidenced by Masson’s trichrome (MT) staining, compared to untreated controls. Quantitative analysis of MT-stained areas indicated that WJ-sEVs^B(SC)^ (p< 0.0001) have greater potential for reversing fibrosis **(Figure 8D (ii))**. Consistent findings were obtained with Sirius Red staining, where the percentage of the red-stained regions was significantly reduced after WJ-sEVs^B(SC)^ treatment relative to WJ-sEVs^N^ (p< 0.0001) **(Figure 8D (iii)).** These findings are consistent with previous studies demonstrating that MSC-derived sEVs^B(SC)^ possess antifibrotic potential by inhibiting hepatic stellate cell activation, reducing extracellular matrix deposition, and promoting tissue repair in experimental models of liver fibrosis.

Additionally, histological grading and fibrosis assessment using the Ishak scoring system (0–6), conducted by a liver pathologist blinded to the treatment groups, revealed that WJ-sEVs^B(SC)^ administration led to a substantial reduction in hepatocellular necrosis, fatty infiltration, vascular congestion, inflammation, sinusoidal dilatation, and fibrosis. The Ishak score for the WJ-sEVs^B(SC)^ -treated groups decreased from F4 to F1, indicating regression of collagen deposition in portal areas and a reduction in fibrous septa when compared to untreated groups **(Figure S2).** These results demonstrate that sEVs^B(SC)^ exhibit enhanced antifibrotic efficacy compared with sEVs^N^, highlighting their potential as a promising therapeutic strategy for reversing established liver fibrosis.

### 2.10 Bi-bioengineered small Extracellular vesicles (sEVs^B(SC)^) modulate fibrotic and inflammatory gene expression, leading to the transcriptional alterations that mitigate liver fibrosis

To further elucidate the molecular mechanisms underlying fibrosis regression, transcriptional changes in fibrotic liver tissue were analyzed following treatment. The gross changes in mice liver tissue after sEVs^B(SC)^ treatment were further analyzed for transcriptional changes by real-time PCR. Fibrotic (Collagen I, α-SMA, TGF-β) **(Figure 8F),** and Inflammatory (TNF-α, IL-6, and IL-10) markers expression was evaluated on day 12 **(Figure 8G)**. WJ-sEVs^B(SC)^ treatment significantly downregulated the expression of key fibrotic markers, including Collagen I (p < 0.001), α-SMA (p < 0.001), and TGF-β (p < 0.0001), compared with the untreated group (Figure 8F). Although WJ-sEVs^N^ treatment also resulted in significant downregulation of these fibrotic markers (Collagen I, α-SMA, and TGF-β; all p < 0.001), its effects were comparatively less pronounced than those observed with WJ-sEVs^B(SC)^ treatment.

Furthermore, treatment with both WJ-sEVs^B(SC)^ and WJ-sEVs^N^ significantly modulated the expression of inflammatory cytokines, as evidenced by the upregulation of *IL-10* (*p* < 0.001) and downregulation of *TNF-α* (*p* < 0.01) and *IL-6* (*p* < 0.001), compared with the untreated group **(Figure 8G).** Such modulation of inflammatory mediators indicates a shift toward an anti-inflammatory and pro-regenerative hepatic microenvironment. These observations demonstrating that MSC-sEVs can attenuate liver fibrosis by suppressing inflammatory signaling and inhibiting hepatic stellate cell activation through the transfer of regulatory miRNAs and anti-inflammatory factors.

### 2.11 WJ-sEVs^B^ Exhibits Superior Anti-Fibrotic Effects in the CCl4-Induced Liver Fibrosis Model by Modulating TGF-β/Smad2/Smad3 Pathway

Following confirmation of the antifibrotic effects of sEVs^B(SC)^, we explored the mechanisms underlying fibrosis reversal. we examined the TGF-β/Smad signaling pathway, a key regulator of hepatic stellate cell activation and extracellular matrix deposition during liver fibrosis. In the CCl₄-induced liver fibrosis model, the untreated group exhibited a significant increase in Smad2/3 phosphorylation and nuclear translocation (p < 0.0001). Mechanistically, Western blot analysis revealed that WJ-sEVs^B(SC)^ treatment significantly suppressed TGF-β1 protein expression (p < 0.0001), along with the downstream phosphorylation of Smad2 (p < 0.0001) and Smad3 (p < 0.0001), compared with the untreated group. Similarly, WJ-sEVs^N^ treatment significantly reduced the expression of TGF-β1, p-Smad2, and p-Smad3 (p < 0.001 for all) (Figure 8H).

Furthermore, WJ-sEVs^B(SC)^ treatment significantly enhanced Smad7 expression in fibrotic liver tissues (p < 0.0001) compared with the untreated control. WJ-sEVs^N^ treatment also increased Smad7 (p < 0.001) expression relative to the untreated group (Figure 8H).

The upregulation of Smad7 is particularly important as it acts as a feedback inhibitor that prevents excessive activation of Smad2/3 and thereby limits fibrogenic signaling. These results suggest that WJ-sEVs^B(SC)^ effectively suppresses the TGF-β/Smad signaling pathway, preventing excessive ECM accumulation and reversing fibrosis progression.

**Figure S2.**
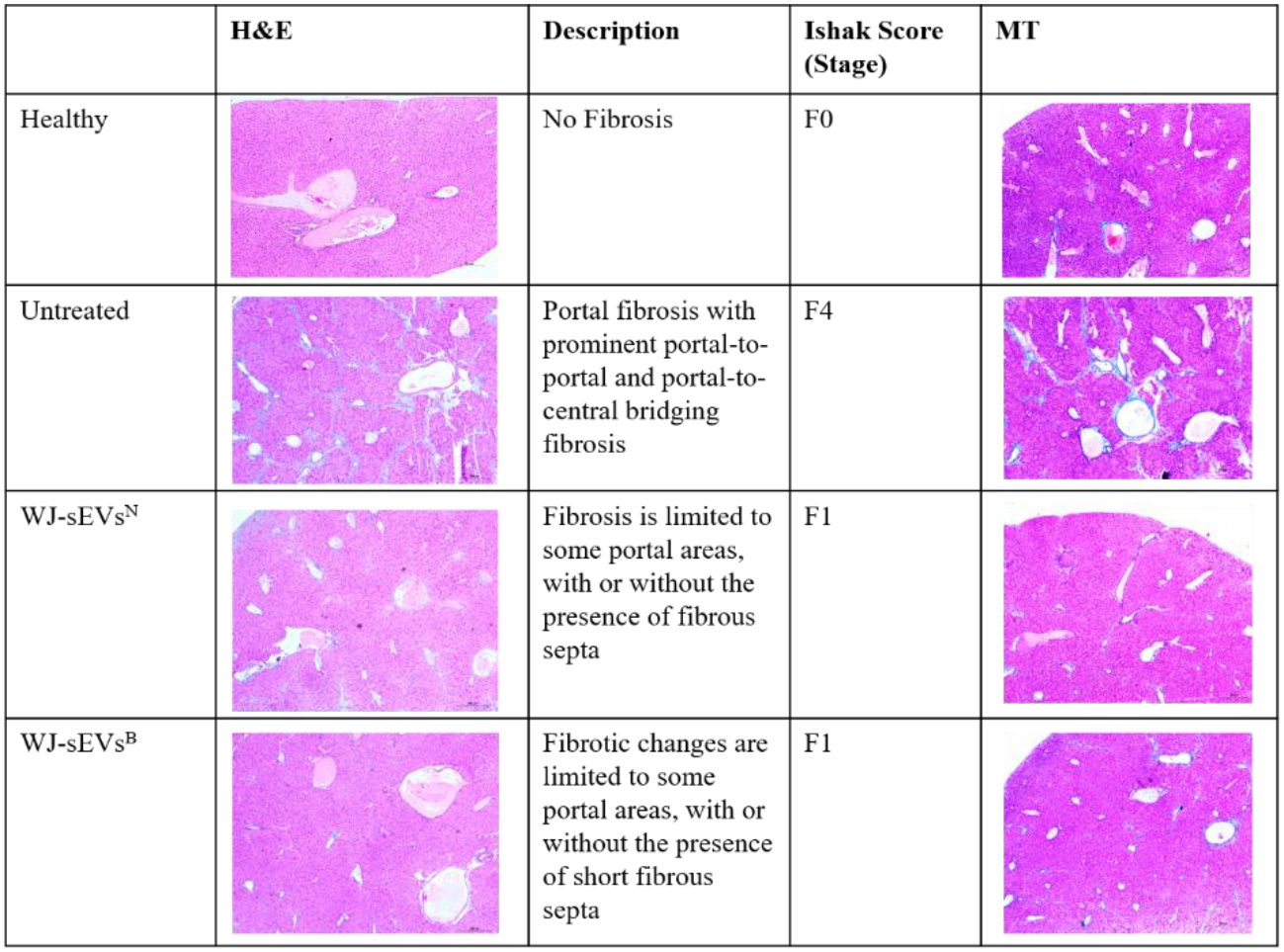
Histological scoring of liver fibrosis regression based on the ISHAK scoring systems.

## 3. Discussion

The current research shows that bioengineering sEVs formed from tissue-specific mesenchymal stem cells greatly improves their targeting, immunomodulation, and antifibrotic effectiveness, making them a more promising treatment option for liver fibrosis [20]. Initially, MSC generated from bone marrow or Wharton’s jelly had traditional mesenchymal traits such as a spindle-shaped form, plastic adherence, the ability to differentiate into three lineages, and the expression of canonical MSC markers; nevertheless, they did not contain any hematopoietic markers. These results corroborate the minimal criteria for MSC identification and are in line with earlier research showing that MSC derived from various tissues often have comparable phenotypic features but might show different functional profiles owing to inherent biological features specific to each tissue [16]. Due to their ability to transfer lipids, proteins, and regulatory RNAs to recipient cells, extracellular vesicles derived from mesenchymal stem cells (MSCs) have recently gained attention as a potential cell-free therapeutic approach. These vesicles are responsible for many of the immunomodulatory and regenerative effects previously associated with MSCs.

The present research adds to the growing body of evidence that shows how cationized pullulan and hepatoprotective miRNAs surface-modified sEVs greatly improved their functional characteristics. Nanocarriers and extracellular vesicles can enhance their liver-targeting capabilities by glycan-mediated surface changes, while pullulan-based polymers have carbohydrate structures that can interact with hepatocyte receptors [6]. There are functional carbohydrate ligands that can interact with receptors, as shown by the lectin-mediated aggregation experiment, which verified surface modification by reversible aggregation when RCA120 was present and dissociation when D-galactose was added [11]. To improve sEVs targeting to certain tissues, such glycan-based engineering approaches have been investigated more and more. It has been suggested that hepatocyte-specific targeting can be improved by modifying with pullulan-derived polysaccharides, as hepatocytes contain many carbohydrate-recognition receptors that enable absorption of glycosylated ligands [6]. Furthermore, the designed sEVs has a high loading efficiency achieved by the bioengineering strategy, which may significantly improve the delivery of therapeutic RNA cargo. Similarly, previous investigations has shown that sEVs produced from MSCs provide therapeutic benefits to damaged liver tissue by transferring regulatory miRNAs that regulate oxidative, fibrogenic, and inflammatory signaling pathways [21,22]. The integrity of naïve and Bi-bioengineered sEVs was not compromised by the engineering procedure, according to comprehensive characterization. Despite a minor increase in sEVs diameter due to surface engineering, nanoparticle tracking analysis showed that particle sizes were within the typical range of small EVs. Prior EV engineering research has also shown such size changes, which are often linked to surface conjugation or cargo loading [23]. The isolation of sEVs was validated by transmission electron microscopy, which showed their conventional cup-shaped structure. The presence of standard sEVs markers, such as ALIX and CD63, and the lack of calnexin, further established the sEVs population’s purity. The MISEVS recommendations, which emphasize the significance of rigorous physicochemical and molecular characterisation for sEVs-based investigations, are in consistent with our findings [24]. The fact that the zeta potential changed from negative to positive values after cationized pullulan modification provided additional evidence that the surface engineering was successful. Alterations in surface charge are known to influence vesicle interaction with cellular membranes because positively charged particles may exhibit stronger electrostatic interactions with negatively charged cell membranes, thereby facilitating enhanced cellular uptake.

The improved targeting capability of the modified vesicles was shown by the fact that HepG2 hepatocytes internalized PKH-labeled sEVs^B^ via ASGPR at a much higher rate than sEVs^N^. Because the ASGPR receptor facilitates receptor-dependent endocytosis in liver cells and detects ligands containing galactose, it is one of the most extensively used channels for hepatocyte-specific drug delivery. Pullulan and its derivatives have been found to bind specifically to ASGPR, which allows for effective transport of therapeutic drugs to hepatocytes, and hence a high liver-targeting capability. These results are in agreement with those of Tamura et al., who showed that cationized pullulan-modified sEVs were more effectively internalized by HepG2 cells than unmodified ones, mostly via ASGPR-mediated uptake, and had a better therapeutic impact in models of liver injury [11]. Cationized pullulan forms a stable complex with native sEVs through electrostatic interactions, allowing for easier cellular contact and absorption. Following systemic treatment, this change improves sEVs internalization efficiency, biodistribution, and retention in liver tissue. The fact that sEVs^B^ showed a preference for absorption by hepatic cells over non-hepatic fibroblasts at 6 hours adds credence to the idea that it can target specific tissues. Prior research has demonstrated that glycan-engineered vesicles or EVs modified with ligands have enhanced receptor-mediated endocytosis, leading to better cellular internalization and tissue specificity [11]. When it comes to liver illnesses, tailored delivery systems are invaluable. By increasing accumulation at the site of damage, treatment efficacy may be improved while off-target dispersion is minimized.

In addition to improved targeting, the Bi-bioengineered sEVs demonstrated potent immunomodulatory properties. The enhanced Arg1 and CD206 expression levels, whereas reduced iNOS expression, suggesting that sEVs^B^ treatment induced macrophage polarization away from the pro-inflammatory M1 phenotype and toward the anti-inflammatory M2 phenotype. Previous research has shown that inflammatory signaling pathways may be suppressed by regulatory miRNAs and cytokines delivered by sEVs produced from MSCs, which in turn modify macrophage phenotypes [16]. Macrophage polarization is an important factor in the development of liver damage and fibrosis. Contributing to immune control and tissue regeneration, MSC-EVs have been demonstrated to block pro-inflammatory immune responses while increasing anti-inflammatory cells such regulatory T cells and M2 macrophages [28–30]. Suppressing T-cell proliferation and promoting regulatory T-cell induction provided additional evidence of the immunosuppressive effect of sEVs^B^. It has been observed that sEVs produced from MSCs can influence adaptive immunological responses by transferring immunoregulatory substances that promote tolerance and limit T-cell activation. In chronic liver disorders, when inflammation and immunological activation persist and cause fibrosis to advance, these effects are especially important. Significantly, sEVs^B^ produced from WJ-MSCs had more potent immunomodulatory effects than sEVs obtained from BM-MSCs. This finding is in line with other research indicating that MSC derived from perinatal sources, including Wharton’s jelly, have better immunoregulatory capabilities than MSC derived from adult tissues. Another important observation of this study also found was the ability of sEVs^B^ to reduced mitochondrial oxidative stress. Hepatocyte damage and fibrogenesis are mostly caused by mitochondrial malfunction and an excess of reactive oxygen species (ROS) production. The fact that sEVs therapy restored mitochondrial membrane potential and reduced mitochondrial superoxide levels implies that these sEVs have cytoprotective effects via enhancing mitochondrial homeostasis. By transferring antioxidant enzymes and regulatory RNAs that regulate cellular redox signaling pathways, sEVs produced from MSCs can reduce oxidative stress and restore mitochondrial function, according to previous studies. The survival of liver cells and the arrest of further liver damage may depend on this mitochondrial protection [25–27]. In this in vivo study, we examined how cationized pullulan modification affected sEVs accumulation in wounded liver tissue. Following systemic dosing, the in vivo biodistribution investigation showed that Bi-bioengineered sEVs had better liver localization. The fast clearance of EVs from circulation and their accumulation largely in reticuloendothelial organs such the liver, spleen, and lungs after intravenous administration is well-established. The modified sEVs may be targeted specifically to diseases based on the considerably larger accumulation seen in fibrotic liver tissue compared to healthy liver. Prior research has demonstrated that damaged tissues frequently have altered receptor expression and increased vascular permeability, both of which can improve EV homing to diseased areas [17]. Also, by enhancing receptor-mediated cellular uptake, surface engineering techniques like ligand conjugation or glycan modification can greatly enhance tissue-specific EV targeting.

Strong antifibrotic activity was established by sEVs^B^ in the CCl4-induced mouse model of liver fibrosis, which is in line with their increased targeting and immunomodulatory capabilities. There was a marked improvement in liver function indicators including ALT, AST, and albumin levels and a reduction in histological signs of fibrosis such collagen deposition and inflammatory infiltration after treatment with WJ-sEVs^B^. These results are in line with earlier research showing that sEVs produced from MSCs can reduce liver fibrosis by encouraging hepatocyte regeneration, reducing extracellular matrix deposition, and regulating hepatic stellate cell activation [16,17]. Activated hepatic stellate cells represent the primary source of fibrotic extracellular matrix in chronic liver disease, and targeting their activation has been widely recognized as a key strategy for fibrosis reversal. At the molecular level, sEVs^B^ significantly modulated the expression of key fibrotic and inflammatory genes in liver tissue. The anti-inflammatory cytokine IL-10’s elevation and the downregulation of collagen I, α-SMA, TGF-β, TNF-α, and IL-6 suggest a change toward a hepatic milieu that is less prone to inflammation and fibrosis. In prior research, it was found that EVs produced from MSCs reduced inflammatory signaling and profibrotic gene expression in models of liver damage, suggesting a potential transcriptional regulation [17]. Hepatic fibrogenesis is primarily influenced by transforming growth factor-β signaling, which activates hepatic stellate cells and encourages the deposition of extracellular matrix. The suppression of the TGF-β/Smad signaling cascade and the inhibition of stellate cell activation are the mechanisms by which MSC-derived EVs might reduce liver fibrosis, as shown in sEV several studies [16]. This study’s mechanistic investigation provided more evidence that sEVs^B^ blocked TGF-β/Smad signaling by lowering TGF-β1 expression and phosphorylated Smad2/3 levels, while increasing Smad7 levels, a negative regulator of the system. Typically, when TGF-β signaling is activated, Smad2 and Smad3 are phosphorylated and moved to the nuclear compartment. This promotes the transcription of fibrogenic genes, which are in charge of producing collagen and accumulating extracellular matrix. Thus, a significant treatment strategy for halting the advancement of fibrosis is the blocking of this route. According to previous research, sEVs produced from MSCs have the ability to hinder TGF-β-mediated signaling, which in turn decreases activation of hepatic stellate cells and collagen deposition. The results show that compared to naïve sEVs, Bi-bioengineered MSC-derived sEVs have better therapeutic efficacy due to improved hepatocyte targeting, reduced oxidative stress, and suppression of key profibrotic signaling pathways, as well as improved immunomodulatory activity. These findings corroborate the increasing amount of research that points to therapeutics based on extracellular vesicles as a viable cell-free approach to treating chronic liver illnesses like fibrosis. To further optimize EV-based treatments for clinical applications in hepatology, surface modification and targeted cargo loading might be key techniques, since the modified vesicles showed improved biological activity. Bi-bioengineered MSC-derived sEVs therapies show encouraging therapeutic effectiveness in this investigation, but there are still significant obstacles to overcome before they can be translated into clinical practice. The biodistribution and long-term safety of modified sEVs is a big concern. Additional research in large animal models is needed to understand the in vivo destiny, possible off-target effects, and clearance processes of sEVs, even though they are typically thought to be less immunogenic than cell-based treatments.

## 4. Experimental Section

### 4.1 Reagents and antibodies

High Glucose (HG)-Dulbecco’s modified Eagle medium (DMEM), RPMI 1640, and Low Glucose (LG)-DMEM were purchased from Gibco, USA. Fetal bovine serum value FBS and mesenchymal stem cell qualified FBS were purchased from Gibco in India. STEMPRO® MSC Serum Free Medium CTS, 100X Antibiotic-Antimycotic solution, and PierceTM BCA Protein Assay Kit were bought from Thermo Fisher Scientific, USA. JC-1 Kit, Cell Counting Kit-8, and PKH26 Red Fluorescent Cell Linker Kit are all manufactured by Invitrogen in the United States. The lysis buffer for radioimmunoprecipitation assays (RIPA), phytohemagglutinin (PHA), interleukin-2 (IL-2), and phorbol 12-myristate 13-acetate (PMA) were acquired from Sigma, USA. The following antibodies were taken from Genetex, USA: ASGPR, CD-63, ALIX, Flotillin, calnexin, and GAPDH. Antibodies against CD206, Arginase, and iNOS were acquired from G-Biosciences, USA. CellTraceTM CFSE Cell Proliferation Kit were purchased from BD Biosciences in the USA. The spermine, pullulan, and carbonyldiimidazole (CDI) were purchased from Sigma in the US. The US-based company Life Technologies supplied the MitoSOX red. The miRNeasy small kit, PCR starting kit, and Qiazol were all acquired from Qiagen in the Netherlands. CD3, CD4, CD8, CD45RA, CXCR3, CXCR5, CCR10, CCR4, CCR7, CCR6, CD105, CD90, CD73, CD29, HLA-class I, HLA-class II, and CD34/45 were acquired from BD Pharmingen, France, along with SYBR Green Master Mix and protease inhibitors from Promega, US. The TRIzol reagent and phalloidin were bought from Invitrogen in the US. Applied Biosystems of Invitrogen, USA, sold a High-Capacity cDNA Reverse Transcription Kit.

### 4.2 Cell lines

The Human HEPG2 and THP 1 cell lines were kindly gifted by the Institute of Liver and Biliary Sciences (ILBS) and the All-India Institute of Medical Sciences (AIIMS), New Delhi, India respectively. The HEPG2 cells were cultured in HG-DMEM with 10% FBS and 1% Antibiotic-Antimycotic solution added for their maintenance. The THP cells were cultured in RPMI-1640 media with 10% FBS and 1% antibiotic-antimycotic solution added.

### 4.3 Isolation of Peripheral blood mononuclear cells

Our study involved the use of human samples thus we obtained ethical approval from Institute Ethics Committee (IEC) (IECPG-87/07.03.2023) of All India Institute of Medical Sciences, New Delhi, India. Human peripheral blood mononuclear cells (PBMNCs) were obtained from healthy volunteers (n=5) after obtaining the consent from all the participants following ethical standards. Briefly, 9 mL of peripheral blood was drawn into heparinized vacutainer tubes (BD Biosciences, USA) and PBMNCs were separated using a density gradient centrifugation process based on Ficoll-Paque (Axis-Shield, Oslo, Norway). A 10% FBS and 1% antibiotic-antimycotic solution supplemented RPMI 1640 media was used for cell culture [19].

### 4.4 Isolation and characterization of MSC

Ethical permission was obtained from the Institutional Committee for Stem Cell Research (IC-SCR) (Ref No. IC-SCR/140/23 (o)), AIIMS, New Delhi), and MSC were extracted from healthy donors with their written consent for the study. Human bone marrow-derived MSC (BM-MSC) and Wharton’s jelly-derived MSC (WJ-MSC) were utilized in this investigation. The patient’s bone marrow was taken from a donor (n=3) who was visiting Dr. B. R. Ambedkar IRCH, AIIMS, New Delhi, for a regular medical test. Isolated BM-MSC were grown in 1X LG DMEM with 10% MSC grade FBS and 1% antibiotic-antimycotic solution at 37°C in a 5% CO2 incubator. A total of three umbilical cords were obtained from healthy individuals (ranging in age from 20-35 years) who underwent normal vaginal or cesarean delivery at the All India Institute of Medical Sciences (AIIMS) in New Delhi, India. Briefly, the umbilical cord was gently removed from the Placenta in the transport medium and then rinsed with 1X PBS that contained 1% antibiotics. Using a surgical blade, the cord was sliced to reveal Wharton’s jelly portion, which was then finely minced. The Wharton’s jelly was put in a 35mm culture dish with LG-DMEM with 10% MSC grade FBS and 1% antibiotic-antimycotic solution and incubate overnight at 37°C with 5% CO2. The International Society for Cell and Gene Therapy (ISCT) guidelines were followed when characterization of MSC was performed at passage 3, following subculturing at about 80% confluency. Positive surface markers for immunophenotypic characterisation were measured by flow cytometry (Beckman Coulter, USA) for CD105, CD90, CD73, CD29, and HLA class I; negative markers for hematopoietic and immunological function were measured by CD34, CD45, and HLA class II. The data was analyzed using Kaluza software (2.1 version). The confirmation of multipotency was achieved by tri-lineage differentiation into osteogenic, adipogenic, and chondrogenic lineages, following techniques that had been previously established protocols [13,14]. At passage 3, we pooled BM-MSC (n=3) and WJ-MSC (n=3) to ensure homogeneity in subsequent experiments.

### 4.5 Altering the microRNAs cargo in tissue-specific hMSC-sEVs

Selective miRNAs (miR-125b-5p) exhibiting hepatoprotective activity was overexpressed based on the previously identified miRNA in BM-MSC and WJ-MSC by using mimics and lipofection-based transfection technique via RNAi lipofectamine and sEVs were isolated. Briefly, BM-MSC and WJ-MSC were transfected with miRNA mimics using Lipofectamine RNAi reagent in accordance with the instructions provided by the manufacturer. The cells were cultured in serum-free media for 48 hours after transfection. Conditioned media were then collected, and sEVs were isolated using sucrose density gradient ultracentrifugation. The enrichment of miR-125b-5p in Bi-bioengineered sEVs (BM-MSC-sEVs and WJ-MSC-sEVs) was validated by quantitative real-time PCR (qRT-PCR) [18]

### 4.6 Bioengineering of MSC-sEVs

Following cargo modification, sEVs was surface-engineered to target hepatocytes via the predominantly expressed galactose-binding ASGPR, thereby enhancing hepatocyte-specific homing of Bi-bioengineered sEVs.

An activation approach involving CDI was used to add spermine to the hydroxyl groups of pullulans. 50ml of dehydrated dimethyl sulfoxide containing 50mg of pullulan was supplemented with spermine and CDI. Obtaining samples of cationized pullulan was achieved by dialyzing the reaction mixture against ultra-pure double-distilled water for 2 days using a dialysis membrane with a molecular weight cut-off of 12,000-14,000. This was followed by 20 hours of agitation with a magnetic stirrer at 35 °C. 10µg of cationized pullulan and 30µg of sEVs^B^ were mixed, and then the mixture was left at room temperature for 15 minutes [11].

### 4.7 Detection of cationized pullulan on the surface of sEVs^B^

The lectin-induced aggregation technique was used to assessed the presence of cationized pullulan on the surface of sEVs^B^. In a PBS solution with a concentration of 50 µg/100 µl, lectins recognizable by galactose (RCA120) from Ricinus communis were combined with 30 µg of sEVs^B^ modified with 10 µg of pullulan. The mixture had spermine added at a rate of 6.0 mol%. At room temperature, the aggregation was identified by observing a shift in turbidity at a 500 nm wavelength. D-galactose was introduced 40 min following the injection of RCA120, to validate the specificity of the lectin-sugar interaction [11].

### 4.8 Isolation and characterization of Naïve & Bi-bioengineered MSC-derived small Extracellular Vesicles (sEVs^N^ & sEVs^B^)

sEVs were isolated from Naive and Bi-bioengineered BM-MSC (BM-MSC^N^ & BM-MSC^B(S)^ or BM-MSC^B(C)^ or BM-MSC^B(SC)^) and WJ-MSC (WJ-MSC^N^ & WJ-MSC^B(S)^ or WJ-MSC^B(C)^ or WJ-MSC^B(SC)^) using a one-step sucrose ultracentrifugation-based method by Optima XPN100 ultracentrifuge in a swinging bucket rotor (Beckman Coulter, USA). Briefly, MSCs^N^ & MSCs^B^ were cultured in STEMPRO® MSC Serum Free Medium CTS for 48 hours, and the conditioned medium was collected for the isolation of sEVs^N^.& sEVs^B^ respectively. The conditioned medium was centrifuged at 300×g for 10 minutes to remove cellular debris followed by 10,000×g for 30 minutes to remove microvesicles. The supernatant was collected without disturbing the pellet and added over 30% sucrose solution layer. Then, it was centrifuged at 100,000×g at 4°C for 90 minutes. The sucrose layer was collected and washed with PBS at 100,000 × g for 90 minutes to obtain sEVs^N^ & sEVs^B(S)^ or sEVs^B(C)^ or sEVs^B(SC)^ pellets. sEVs^N^ & sEVs^B(S)^ or sEVs^B(C)^ or sEVs^B(SC)^ were resuspended in 500 µl PBS and stored at -80°C until further use. BM-sEVs^N^ and WJ-sEVs^N^ were used as a control. sEVs^B^ and sEVs^N^ were quantified using a Pierce™ BCA protein assay kit.

#### Characterization of sEVs

The sEVs^N^ and sEVs^B(SC)^ were characterized as per the MISEVS 2023 Guidelines with the following techniques:

#### Nanoparticle tracking analysis

The sEVs were diluted (1:10) in PBS and acquired for particle concentration and size distribution using NanoSight LM20 (Malvern Instruments Company, United Kingdom). The Brownian motion of each particle was tracked between frames and the size was calculated using the Stokes-Einstein equation [15].

#### Zeta potential

The sEVs were acquired for charge distribution using Malvern Nano zeta sizer (Malvern Instruments Company, United Kingdom). The zeta potential of each particle was tracked between frames [16].

#### Transmission electron microscopy (TEM)

The sEVs were diluted at a concentration of 1:10 in PBS and placed on Formvar-carbon-coated copper grids and adsorbed for 5 minutes. The grids were stained with 2% phosphotungstic acid solution for 1 minute. Then, grids were air-dried and observed under the transmission electron microscope (Tecnai, FEI, USA) [15].

#### Western blotting

Protease inhibitors were added to the RIPA lysis buffer in order to lyse the sEVs. A BCA protein assay kit was used to quantify the concentration of sEVs lysates. A 12% SDS-PAGE gel was used using reducing conditions for ALIX and calnexin and non-reducing conditions for CD-63, with 25μg of sEVs lysate as the sample. Then, a wet transfer technique (Bio-Rad, USA) was used to transfer the sample to a PVDF membrane (MDI). Before incubating with the primary antibodies CD-63 (1:500 dilution), ALIX (1:1000 dilution), calnexin (1:3000 dilution), cleaved caspase 3 (1:1000 dilution), and GAPDH (1:3000 dilution) overnight at 4°C, the blot was blocked with 5% BSA in 1X TBS-T solution at room temperature for 1 hour. The blot was subsequently subjected to five-minute washes with 1X TBST before being incubated with HRP-conjugated secondary antibody for one hour at room temperature. Before being developed using an ECL imager (Bio-Rad, USA), the blot was washed three times with 1X TBS-T [15].

The liver tissue was homogenized in RIPA lysis solution with a protease inhibitor cocktail to extract the total protein. A BCA assay was used to measure protein concentrations, and 25 µg of protein was separated on a 12% SDS-polyacrylamide gel before being transferred to PVDF membranes. Primary antibodies [mTGF-β1, mp-Smad2/3, and mSmad7 (1:1000)] were incubated overnight at 4°C after the membranes were blocked with 5% BSA in 1X TBS-T. An ECL imager was used for the development after incubating the membranes with secondary antibodies conjugated with HRP for 1 hour at room temperature following washing. The relative protein expression levels were normalized to mGAPDH as a loading control, and densitometric analysis was performed using ImageJ software to quantify band intensities.

### 4.9 sEVs uptake assay

Following the manufacturer’s instructions, both sEVs^N^ and sEVs^B(SC)^ were fluorescently labeled. In brief, PBS containing the respective sEVs was incubated with 4mg/mL PKH-67 and PKH-26 solutions. Ultracentrifugation at 100,000×g for 1 hour at 4°C was used to remove the excess dye from the labeled sEVs. The resulting sEVs pellets were washed three times before being resuspended in PBS. 30 µg/mL of sEVs^N^ or sEVs^B(SC)^ were co-cultured with HEPG2 (hepatocyte cells) and IHF cells (non-hepatocyte cells) 6h respectively, and the cells were then washed with PBS and fixed in 4% PFA. The uptake of PKH-26 labeled sEVs by HEPG2 and IHF was then observed by laser confocal microscopy and analyzed by ImageJ software [17].

### 4.10 Macrophage polarization

To evaluate the immunomodulatory potential of sEVs^B^, THP-1 cells were seeded at a density of 1×10^6^ cells/well in a 6-well plate. THP-1 cells were differentiated into M0-like macrophages using 25 ng/mL PMA for 24h in RPMI-1640 medium. “M0-like macrophages were then polarized into M1-macrophages by treatment with 10 ng/mL of Lipopolysaccharide (LPS) for 24h. M1-macrophages were treated with 30 µg/mL BM-sEVs^N^ or BM-MSC^B(S)^ or BM-MSC^B(C)^ or BM-MSC^B(SC)^ or WJ-sEVs^N^ or WJ-MSC^B(S)^ or WJ-MSC^B(C)^ or WJ-MSC^B(SC)^ for 48h. The treated macrophages were subsequently characterized with anti-human CD206-PE, Arginase 1-APC, and iNOS-FITC antibodies using flow cytometry (Beckmann Coulter, USA) and analyzed using Kaluza software version 2.1 [16].

### 4.11 T-cell proliferation and induction of Treg

PBMNCs were labeled with 1 µM CFSE for 20 min at 37 °C and subsequently stimulated with PHA (5 µg/mL) and IL-2 (50 IU/mL) for 48 h. Following activation, PHA-stimulated PBMNCs were treated with 30 µg/mL of BM-sEVs^N^ or BM-MSC^B(S)^ or BM-MSC^B(C)^ or BM-MSC^B(SC)^ or WJ-sEVs^N^ or WJ-MSC^B(S)^ or WJ-MSC^B(C)^ or WJ-MSC^B(SC)^ and cultured for an additional 3 days.

T-cell proliferation was assessed using the CellTrace™ CFSE Cell Proliferation Assay Kit, along with fluorochrome-conjugated antibodies against CD3 and CD4, and enumerated using DxFlex flow cytometer (Beckman Coulter, USA) [18]. After a total of 5 days of culture, the frequency of regulatory T cells (Tregs; CD3⁺CD4⁺CD25⁺FOXP3⁺) was determined by flow cytometry and data were analyzed using Kaluza software (version 2.1) [16, 19].

### 4.12 Enumeration of effector memory helper T cell subtypes (Th1, Th2, and Th17)

The proportion of Th1, Th2, and Th17 were enumerated in the 5-day co-culture of 30 µg/mL BM-sEVs^N^ or BM-MSC^B(S)^ or BM-MSC^B(C)^ or BM-MSC^B(SC)^ or WJ-sEVs^N^ or WJ-MSC^B(S)^ or WJ-MSC^B(C)^ or WJ-MSC^B(SC)^ and activated T-cell by staining with fluorochrome-conjugated anti-human monoclonal antibodies against CXCR3, CXCR5, CCR10, CCR4, CCR7, CCR6 at 37°C for 30 mins followed by staining with anti-human CD3, CD4, CD8, CD45RA monoclonal antibodies at room temperature for 30 mins and the proportion of Th1, Th2, Th17 was enumerated using DxFlex flow cytometer (Beckmann Coulter) [19].

### 4.13 Intracellular reactive oxygen species (ROS) assay

Intracellular reactive oxygen species (ROS) levels were assessed using MitoSOX™ Red, following the manufacturer’s instructions. Briefly, HEPG2 cells were seeded in a 6-well plate at a density of 1 × 10⁶ cells/well. Cells were exposed to 100 μM H₂O₂ for 30 min to induce oxidative stress followed by washing of cells twice with 1X PBS, cells were treated with 30 µg/mL of BM-sEVs^N^ or BM-MSC^B(S)^ or BM-MSC^B(C)^ or BM-MSC^B(SC)^ or WJ-sEVs^N^ or WJ-MSC^B(S)^ or WJ-MSC^B(C)^ or WJ-MSC^B(SC)^ for 24 h.

Following treatment, cells were incubated with 4 µM MitoSOX™ Red in their respective media for 20 min at 37°C with 5% CO₂ in the dark. The percentage of ROS-positive cells was quantified using DxFlex flow cytometer (Beckman Coulter, USA) and analyzed using Kaluza Software Version 2.1 [16].

### 4.14 Mitochondrial membrane permeability assay

HEPG2 cells (1*10^5^ cells/well) were seeded in a 6-well plate. The cells were treated with 100 μM H_2_O_2_ for 30 min to induce mitochondrial damage. Cells were then washed twice with 1X PBS and treated with 30 μg/mL BM-sEVs^N^ or BM-MSC^B(S)^ or BM-MSC^B(C)^ or BM-MSC^B(SC)^ or WJ-sEVs^N^ or WJ-MSC^B(S)^ or WJ-MSC^B(C)^ or WJ-MSC^B(SC)^ 24h. After treatment, cells were incubated with JC-1 dye in respective media at 37°C with 5% CO_2_ in the dark for 20min as per manufacturer’s instructions. The quantification of JC-1 monomer/JC-1 aggregates ratio was performed using DxFlex flow cytometr (Beckmann Coulter, USA) and analyzed using Kaluza Software Version 2.1.

### 4.15 Quantitative real-time polymerase chain reaction (qRT-PCR): miRNA expression

Total RNA was extracted from the BM-sEVs^N^, BM-MSC^B(S)^, BM-MSC^B(C)^, BM-MSC^B(SC)^ or WJ-sEVs^N^, WJ-MSC^B(S)^, WJ-MSC^B(C)^, WJ-MSC^B(SC)^ using Qiazol Reagent and miRNA was isolated using miRNeasy mini kit as per manufacturer’s protocol. The miRNA concentration and purity were measured by a Nanodrop 2000 Spectrophotometer (Thermo Scientific, USA). cDNA was prepared using a PCR starter kit. qRT-PCR was performed in triplicate with a PCR starter kit in CFX96 Real-Time System (Bio-Rad, USA). hsa-miR-16-5p was used as an internal control to normalize the gene expression. hsa-miR-125b-5p expression levels were determined using the 2-ΔΔCt method [16].

#### RNA expression

For the isolation of total RNA from THP1 cells and liver tissue after treatment with sEVs^N^, or sEVs^B^, Total RNA was isolated from THP1 cells, and liver of mice (control and treated) using phenol-chloroform extraction method using manufacturer’s/ standardized/previously established protocol. Then, 2 μg total RNA was reverse transcribed to give cDNA using the High-Capacity cDNA Reverse Transcription Kit”. Quantitative real-time polymerase chain reaction (qRT-PCR) was performed using a CFX96 Real-Time System (Bio-Rad). Glyceraldehyde-3 phosphate dehydrogenase (GAPDH) was used as the housekeeping gene to normalize the gene expression. qRT-PCR was performed in triplicate using SYBR Green Master Mix according to the manufacturer’s instructions. The comparative 2−ΔΔCt method was performed to evaluate the mRNA expression of IL-1β, TNF-α, IL-10, mCOL-1, mαSMA, mTNF-α, mTGF-β, mIL-10, mIL-6 [16].

### 4.16 Animals

Institute Animal Ethical Committee (IAEC) approval (IAEC Number: 422/IAEC-1/2023) was obtained for all experimental procedures by the AIIMS in New Delhi, India. For our investigation, we used male and female C57BL/6 mice that were 10-12 weeks old and weighed 24±2 grams. The animal facility provided the mice with free access to normal food and water. The conditions were controlled to be between 21°C and 23°C with 50% relative humidity, and they were kept under a 12-hour light/dark cycle.

#### 4.16.1 Establishment of CLD mice model using carbon tetrachloride and WJ-sEVs^N^ & WJ-sEVs^B^ administration

A total of 50 mice were randomly allocated into four experimental groups and assessed at three predefined time points (Day 1, Day 5, and Day 12; n = 5 per group per time point). The experimental groups were as follows: Group I (Healthy/Sham), Group II (CCl₄-induced, control), Group III (CCl₄-induced treated with WJ-sEVsᴺ), and Group IV (CCl₄-induced treated with WJ-sEVsᴮ). Randomization was performed prior to treatment allocation, and outcome assessment was conducted in a blinded manner to minimize experimental bias.

To establish a CLD model, CCl_4_ diluted in olive oil (v/v) was administered via intraperitoneal (i.p.) injection twice weekly for 6 weeks. “The dosing regimen for both control and treatment groups consisted of intraperitoneal administration of CCL_4_ at escalating doses of 0.1 mL/kg for the initial two weeks, 0.2 mL/kg for the subsequent two weeks, and 0.5 mL/kg for the final two weeks to induce CLD. After 24h from the final CCL_4_ dose, mice were received either WJ-sEVs^N^ or WJ-sEVs^B^. sEVs via intravenous (i.v.) injection at a dose of 150 μg in 100 μl of 1X PBS per mouse. Control mice received 100μl of 1 X PBS alone. Mice were euthanized by exposing them to CO_2_ inhalation in a controlled chamber, and sacrificed on Day 1, Day 5, and Day 12 post-treatment. Liver and blood samples were collected from each mouse for subsequent analysis [16,17].

#### 4.16.2 Biodistribution analysis of sEVs

Isolated WJ-sEVs^N^ and WJ-sEVs^B^ were labeled with the fluorescent lipophilic tracer DiR (1,1-dioctadecyl-3,3,3,3-tetra-methylindotricarbocyanine iodide) (D12731, Invitrogen, Life Technologies, USA),10 µM at room temperature for 15 mins. Unbound dye was removed by washing the labeled sEVs with 10 mL of 1× PBS, followed by ultracentrifugation at 120,000 × g for 90 min. The resulting DiR-labeled sEVs were resuspended in 1× PBS [17].

The cells were centrifuged at 1200 rpm for 10 min to remove excess dye and resuspended in 1X PBS. sEVs was washed with 10 ml of 1X PBS, followed by ultracentrifugation for 90 min at 1,20,000 g to remove the free dye. The resulting sEVs were resuspended in 1X PBS.

24 hours after the final CCl₄ administration, DiR-labeled sEVs^N^ or sEVs^B^ were administered to mice via intravenous (i.v.) injection through the tail vein. *In vivo* fluorescence imaging was performed on Day 12 using the IVIS® Lumina XR In Vivo Imaging System (PerkinElmer, USA) [17]. For ex vivo biodistribution analysis, fluorescence signals were quantified using Living Image® software.

#### 4.16.3 sEVs^B^ localization in Liver Tissue

To localise the sEVs^N^ and sEVs^B(SC)^in the liver tissue, both were incubated with 10 μM fluorescent lipophilic tracer DiR (1,1-dioctadecyl-3,3,3,3-tetramethylindotricarbocyanine iodide) as per the previously standardized procedure. A total of 6 animals were subjected to CLD (n=6) as described above, and sEVs^N^ or sEVs^B(SC)^were injected intravenously post-model development. At D12 each, animals were sacrificed and the liver tissue was harvested. The liver tissue was collected and embedded in optimal cutting temperature (OCT) compound and blocks were frozen over dry ice. Liver tissue was sectioned at 8μm thickness using a cryomicrotome (HM525MX; Thermo Fisher Scientific, USA), air-dried, fixed with paraformaldehyde (2% *v*/*v*), and counterstained using DAPI (1μg/mL). Fluorescent images were obtained using an Olympus IXplore Pro Microscope (Olympus, Japan).

#### 4.16.4 Histopathological Analysis

Liver tissues were fixed in 10% neutral buffered formalin at 4 °C for 24h, followed by paraffin processing and embedding. Paraffin sections of 4 μm thickness were prepared for histological analysis. Sections were stained with hematoxylin and eosin (H&E), Sirius Red (SR) staining as well as Masson’s trichrome (MT) staining using standard established protocols. To assess the degree of liver fibrosis, digital images of fibrotic regions were acquired from the MT-stained sections for each mouse. Collagen deposition was quantified using ImageJ software (version 1.34) [16,17].

#### 4.16.5 Biochemical Analysis

The blood was collected from the retro-orbital sinus of both control and treated mice. The plasma levels of alanine aminotransferase (ALT), aspartate aminotransferase (AST), and albumin (ALB) were quantified using the Automated Biochemical Analyzer (AU-680, Beckman, Germany) [16,17].

### 4.17 Statistical analysis

In this study, all statistical analyses were conducted through GraphPad Prism 8.4.3 software. An unpaired student’s *t-*test was used to compare the two groups. One-way and tukey’s post hoc tests compared three or more groups. A p-value of <0.05 was considered statistically significant.

## Ethics Statement

The study was commenced after obtaining ethical approval from the Institutional Ethical Committee (IEC), Institutional Committee for Stem Cell Research (IC-SCR) and Institutional Animal Ethics Committee (IAEC), AIIMS, New Delhi, India.

## Data Availability Statement

The data that support the findings of this study are available from the corresponding author upon reasonable request.

## Acknowledgments

The authors acknowledge the Sophisticated Analytical Instrumentation Facility, AIIMS, New Delhi, India for their technical support in Electron Microscopy imaging. We also sincerely acknowledge Dr. Amit Kumar Dinda for providing the NTA Facility. The graphical abstract was created using Biorender.com.

## Author Contributions

SM was involved in the study conception, designing and supervision of experiments, interpretation of data, and drafting the manuscript. MM were involved in performing the experimental procedures, data acquisition, analysis, and interpretation, and writing the manuscript.

## References

1. Tham EK, Tan DJ, Danpanichkul P, Ng CH, Syn N, Koh B, Lim RY, Wijarnpreecha K, Teng ML, Nah BK, Sim BK. The global burden of cirrhosis and other chronic liver diseases in 2021. Liver International. 2025 Mar;45(3):e70001.

2. Schwabe RF, Brenner DA. Hepatic stellate cells: balancing homeostasis, hepatoprotection and fibrogenesis in health and disease. Nature reviews Gastroenterology & hepatology. 2025 Jul;22(7):481–99.

3. Sultana M, Islam MA, Khairnar R, Kumar S. A guide to pathophysiology, signaling pathways, and preclinical models of liver fibrosis. Molecular and Cellular Endocrinology. 2025 Mar 1;598:112448.

4. Lan R, Lin J, Chen S, Lu Z, Gong Y, Tan S, Liu X, He W. Communication initiated by hepatocytes: The driver of HSC activation and liver fibrosis. Hepatology communications. 2025 Jul 14;9(8):e0753.

5. Taru V, Szabo G, Mehal W, Reiberger T. Inflammasomes in chronic liver disease: hepatic injury, fibrosis progression and systemic inflammation. Journal of hepatology. 2024 Nov 1;81(5):895–910.

6. Ramírez-Cortés F, Ménová P. Hepatocyte targeting via the asialoglycoprotein receptor. RSC medicinal chemistry. 2025 Feb 1;16(2):525–44.

7. Chiabotto G, Semnani A, Ceccotti E, Bruno S. Extracellular vesicles: emerging therapeutic agents for liver fibrosis. Extracellular vesicles and circulating nucleic acids. 2025 May 7;6(2):216.

8. Chiabotto G, Semnani A, Ceccotti E, Guenza M, Camussi G, Bruno S. Mesenchymal stromal cell-derived extracellular vesicles for reversing hepatic fibrosis in 3D liver spheroids. Biomedicines. 2024 Aug 14;12(8):1849.

9. Zhang H, Xing J, Sun M, Cui Y, Li Y, Hu S, Wang X, Jiang H, Zhang Y, Jiang X, Yang F. Engineered exosomes for targeted microRNA delivery to reverse liver fibrosis. Biomaterials. 2026 Jan 1;324:123510.

10. Zhang Y, Liu H, Zhen W, Jiang T, Cui J. Advancement of drugs conjugated with GalNAc in the targeted delivery to hepatocytes based on asialoglycoprotein receptor. Carbohydrate research. 2025 Jun 1;552:109426.

11. Tamura R, Uemoto S, Tabata Y. Augmented liver targeting of exosomes by surface modification with cationized pullulan. Acta biomaterialia. 2017 Jul 15;57:274–84.

12. Feili X, Wu S, Ye W, Tu J, Lou L. MicroRNA-34a-5p inhibits liver fibrosis by regulating TGF-β1/Smad3 pathway in hepatic stellate cells. Cell biology international. 2018 Sep;42(10):1370–6.

13. Rawat S, Srivastava P, Prabha P, Gupta S, Kanga U, Mohanty S. A comparative study on the immunomodulatory potential of tissue-specific hMSCs: Role of HLA-G. 2018 Jun 1;

14. Soni N, Gupta S, Rawat S, Krishnakumar V, Mohanty S, Banerjee A. MicroRNA-Enriched Exosomes from Different Sources of Mesenchymal Stem Cells Can Differentially Modulate Functions of Immune Cells and Neurogenesis. Biomedicines. 2021 Dec 30;10(1):69.

15. Gupta S, Rawat S, Arora V, Kottarath SK, Dinda AK, Vaishnav PK, et al. An improvised one-step sucrose cushion ultracentrifugation method for exosome isolation from culture supernatants of mesenchymal stem cells. Stem Cell Res Ther. 2018 Jul 4;9(1):180.

16. Mendiratta M, Mendiratta M, Sharma Y, Sahoo RK, Malhotra N, Mohanty S. Uncovering the bequeathing potential of apoptotic mesenchymal stem cells via small extracellular vesicles for its enhanced immunomodulatory and regenerative ability. Stem Cell Research & Therapy. 2025 Jun 7;16(1):290.

17. Gupta S, Pinky null, Vishal null, Sharma H, Soni N, Rao EP, et al. Comparative Evaluation of Anti-Fibrotic Effect of Tissue-Specific Mesenchymal Stem Cells Derived Extracellular Vesicles for the Amelioration of CCl4 Induced Chronic Liver Injury. Stem Cell Rev Rep. 2022 Mar;18(3):1097–112.

18. Sharma Y, Kashyap S, Singh A, Kulshreshtha R, Bhakuni S, Mohanty S. miR-125b-5p and miR-145a-5p modulation drives functional enhancement of Wharton’s Jelly-MSCs derived small extracellular vesicles in response to hypoxia preconditioning. Cell Communication and Signaling. 2025 Oct 2;23(1):407.

19. Mendiratta M, Mendiratta M, Ganguly S, Rai S, Gupta R, Kumar L, Bakhshi S, Dadhwal V, Pushpam D, Malik PS, Pramanik R. Concurrent hypoxia and apoptosis imparts immune programming potential in mesenchymal stem cells: Lesson from acute graft-versus-host-disease model. Stem Cell Research & Therapy. 2024 Oct 29;15(1):381.

20. Liu Y, Chen S, Huang H, Midgley AC, Han Z, Han ZC, Li Q, Li Z. Ligand-Tethered Extracellular Vesicles Mediated RNA Therapy for Liver Fibrosis. Advanced Healthcare Materials. 2025 Jan;14(2):2403068.

21. Tian S, Zhou X, Zhang M, Cui L, Li B, Liu Y, Su R, Sun K, Hu Y, Yang F, Xuan G. Mesenchymal stem cell-derived exosomes protect against liver fibrosis via delivering miR-148a to target KLF6/STAT3 pathway in macrophages. Stem cell research & therapy. 2022 Jul 20;13(1):330.

22. Xu AL, Han L, Yan J, Liu D, Wang W. Effects of mesenchymal stem cells-derived extracellular vesicles on inhibition of hepatic fibrosis by delivering miR-200a. Tissue Engineering and Regenerative Medicine. 2024 Jun;21(4):609–24.

23. Pan X, Zhang S, Xia L, Sun M, Su X, Ke Y, Zhang T, Su L, Lian J, Wu S, Yan X. Unravelling ligand conjugation performance in extracellular vesicles: a quantitative assessment of lipid, protein, and membrane modifications. Journal of Extracellular Vesicles. 2025 Oct;14(10):e70174.

24. Welsh JA, Goberdhan DC, O’Driscoll L, Buzas EI, Blenkiron C, Bussolati B, Cai H, Di Vizio D, Driedonks TA, Erdbrügger U, Falcon-Perez JM. Minimal information for studies of extracellular vesicles (MISEV2023): From basic to advanced approaches. Journal of extracellular vesicles. 2024 Feb;13(2):e12404.

25. Paliwal S, Chaudhuri R, Agrawal A, Mohanty S. Human tissue-specific MSCs demonstrate differential mitochondria transfer abilities that may determine their regenerative abilities. Stem Cell Res Ther. 2018 Nov 8;9(1):298.

26. Maheshwari D, Kumar D, Jagdish RK, Nautiyal N, Hidam A, Kumari R, et al. Bioenergetic Failure Drives Functional Exhaustion of Monocytes in Acute-on-Chronic Liver Failure. Front Immunol. 2022;13:856587.

27. Faria J, Calcat-i-Cervera S, Skovronova R, Broeksma BC, Berends AJ, Zaal EA, et al. Mesenchymal stromal cells secretome restores bioenergetic and redox homeostasis in human proximal tubule cells after ischemic injury. Stem Cell Res Ther. 2023 Dec 10;14(1):353.

28. Zhu Y, Zhang X, Yang K, Shao Y, Gu R, Liu X, et al. Macrophage-derived apoptotic vesicles regulate fate commitment of mesenchymal stem cells via miR155. Stem Cell Res Ther. 2022 Jul 16;13(1):323.

29. Ko JH, Kim HJ, Jeong HJ, Lee HJ, Oh JY. Mesenchymal Stem and Stromal Cells Harness Macrophage-Derived Amphiregulin to Maintain Tissue Homeostasis. Cell Rep. 2020 Mar 17;30(11):3806–3820.e6.

30. Liang ZY, Xu XJ, Rao J, Yang ZL, Wang CH, Chen CM. Mesenchymal Stem Cell-Derived Exosomal MiRNAs Promote M2 Macrophages Polarization: Therapeutic Opportunities for Spinal Cord Injury. Front Mol Neurosci. 2022 Jul 12;15:926928.

